# Nitrate reductase shapes the apoplastic environment and bacterial susceptibility in *Marchantia polymorpha*

**DOI:** 10.64898/2026.11.29.769953

**Authors:** Jiayue Zheng, Yuan Li, Gary Loake, Justin Goodrich

## Abstract

Nitrate reductase (NR) is central to nitrogen assimilation and contributes to multiple physiological and defence processes in angiosperms, but its functions in bryophytes remain poorly understood. Using *Marchantia polymorpha*, we investigated the function of NR and unexpectedly found that loss of NR increased resistance to *Pseudomonas syringae*. Mp*nia1* mutants were generated and tested in bacterial infection assays. To investigate the basis of the altered disease response, we measured immune responses, performed transcriptomic analysis, and examined the physicochemical properties of the apoplast. MpNIA1 is the major functional NR in *M. polymorpha*. Mp*nia1* mutants exhibited no detectable NR activity and severely impaired growth on nitrate-only medium. Loss of MpNIA1 also strongly increased resistance to *P. syringae*. This increased resistance was not accompanied by stronger immune responses. Instead, transcriptomic and physiological analyses revealed broader changes in host physiology, including a substantially more acidic apoplast and increased phenolic content. Consistent with these physiological changes, *in vitro* assays showed that the Mp*nia1* apoplastic environment restricted bacterial proliferation and reduced type III secretion system gene expression. Our findings establish a link between NR-dependent host physiology and bacterial disease outcome, showing how changes in nitrate metabolism can reshape the apoplastic environment and restrict pathogen proliferation and virulence.

## Introduction

Nitrogen is essential for plant growth and productivity. Among the major forms of inorganic nitrogen available to plants, NO_3_^−^ is often abundant in aerobic soils and serves as a major nitrogen source (Forde, 2002). Nitrate assimilation begins with the reduction of nitrate to nitrite by nitrate reductase (NR), encoded by *NIA* genes in many plant species. NR is a multidomain enzyme that transfers electrons from NAD(P)H through its FAD/NAD(P)H reductase domain and cytochrome b₅ heme-binding domain to its molybdenum cofactor (Moco) catalytic domain, where nitrate is reduced to nitrite (Campbell, 1999). As a central component of nitrate assimilation, NR is closely integrated with plant nitrogen metabolism. Beyond its primary role in nitrate assimilation, NR contributes to nitric oxide (NO) homeostasis and has been shown to influence diverse physiological processes, including root development, stomatal regulation and responses to environmental stress (Desikan *et al*., 2002; Chamizo-Ampudia *et al*., 2017; Gupta *et al*., 2025).

NR has long been linked to plant immunity through its contribution to pathogen-induced NO production (Modolo *et al*., 2005). NO is an important signalling molecule in plant immunity that accumulates rapidly following pathogen perception and regulates defence gene expression, ROS production and redox dynamics, and hypersensitive cell death (Delledonne *et al*., 2001; Yun *et al*., 2011). Genetic evidence further supports the role of NR in plant immunity. The *Arabidopsis nia1 nia2* double mutant shows reduced pathogen-induced NO accumulation, an impaired hypersensitive response and increased bacterial proliferation following infection with avirulent *Pseudomonas syringae* (Modolo *et al*., 2006; Oliveira *et al*., 2010). Accordingly, NR has been studied largely in the context of NO-mediated host defence signalling during plant–pathogen interactions. However, as a central component of nitrogen metabolism, NR has broad effects on plant physiology, and whether these contribute to disease outcome remains poorly understood.

For foliar bacterial pathogens such as *Pseudomonas syringae*, the plant apoplast is the principal site of bacterial proliferation during infection (Xin *et al*., 2018). Rather than being a passive extracellular space, the apoplast is a dynamic environment whose nutrient availability, pH, redox state, water status and specialised metabolites are shaped by host metabolism and defence responses (Darino *et al*., 2022; Armer & van der Hoorn, 2026). These conditions can either restrict or support bacterial proliferation, while pathogens can also manipulate the apoplastic environment to favour their own colonisation (Xin *et al*., 2016). In *P. syringae*, successful infection depends critically on the type III secretion system (T3SS), which delivers bacterial effector proteins into host cells to suppress plant immunity and enhance bacterial virulence (Alfano & Collmer, 2004). T3SS expression is also strongly regulated by environmental conditions within apoplast during infection, including nutrient availability, pH and host-derived metabolites (Xie *et al*., 2019; O’Malley & Anderson, 2021). As the physicochemical and metabolic properties of the apoplast are shaped by host physiology, changes in the physiological state of the plant can influence both bacterial proliferation and virulence expression by altering the environment encountered by invading bacteria.

Land plants originated from streptophyte algal ancestors and subsequently diversified into bryophyte and tracheophyte lineages (Harris *et al*., 2022; Bierenbroodspot *et al*., 2024). Among bryophytes, the liverwort *Marchantia polymorpha* (hereafter *Marchantia*) has a long history as a model plant and has re-emerged as a powerful genetic system for investigating the evolution and conservation of biological processes in land plants. Its relatively simple genome, low genomic redundancy and extensive genetic toolkit facilitate functional studies of conserved biological processes (Bowman *et al*., 2017; Kohchi *et al*., 2021). *Marchantia* has also been recognised as a tractable system for studying plant immunity. The establishment of *Marchantia–Pseudomonas* pathosystems has revealed conservation of several immune responses and bacterial virulence mechanisms between bryophytes and angiosperms (Gimenez-Ibanez *et al*., 2019; Yotsui *et al*., 2023). However, compared with the core immune machinery, considerably less is known about how central metabolic processes contribute to immunity in *Marchantia*. That makes nitrate reductase a particularly interesting link in this context, given its established roles in both nitrogen metabolism and immune responses in angiosperms. Nevertheless, whether NR contributes to immunity in *Marchantia*, and whether this involves altered host defence signalling or broader changes in host physiology that modify the apoplastic environment and consequently affect pathogen proliferation and virulence, remains unknown.

Here, we investigated the functions of nitrate reductase in *Marchantia* and examined how NR contributes to plant physiology and immunity. MpNIA1 was identified as the major functional nitrate reductase required for normal nitrate assimilation and development. Loss of MpNIA1 increased resistance to *Pseudomonas*, despite the absence of broadly enhanced immune activation. Instead, Mp*nia1* mutants displayed broad physiological changes, resulting in an apoplastic environment that differed in pH and phenolic content and was less permissive for bacterial proliferation and T3SS-associated gene expression. These findings identify a previously unrecognised role for NR in plant immunity, in which loss of MpNIA1 causes changes in host physiology that modify the apoplastic environment and consequently constrain pathogen proliferation and virulence.

## Materials and Methods

### Plant material and growth conditions

Takaragaike-1 (Tak-1) male *Marchantia polymorpha* was used as the wild type. All mutant and complemented lines used in this study were generated from the Tak-1 genetic background. Plants were maintained asexually and propagated from gemmae on Johnson’s medium containing 1.2% (w/v) agar (Johnson *et al*., 1957). Plants were grown at 22°C under cool white fluorescent light (Philips TL-D/830) at approximately 120 μmol m⁻² s⁻¹ with a 16 h light/8 h dark photoperiod. To induce sexual reproduction, two-week-old plants were transferred to soil and grown in long day conditions under cool white fluorescent light supplemented with 730 nm far red light at approximately 47.5 μmol m⁻² s⁻¹.

### Protein sequence, domain and phylogenetic analysis

Candidate nitrate reductase genes in *Marchantia polymorpha* were identified by protein BLAST searches against the *M. polymorpha* proteome in MarpolBase (https://marchantia.info/) (Tanizawa *et al*., 2026), using the *Arabidopsis thaliana* nitrate reductases AtNIA1 and AtNIA2 as queries. The two highest scoring candidates, Mp2g10860 and Mp5g08490, were further examined by reciprocal BLAST searches and were designated MpNIA1 and MpNIA2, respectively.

Conserved domains in AtNIA1, AtNIA2, MpNIA1 and MpNIA2 were identified using the NCBI Batch CD-Search tool against the Conserved Domain Database (CDD) (Marchler-Bauer & Bryant, 2004; Marchler-Bauer *et al*., 2011; Wang *et al*., 2023). Schematic representations of the protein domain architectures were generated based on the resulting domain annotations.

For phylogenetic analysis, the AtNIA2 protein sequence was used to identify homologous nitrate reductases from representative green plant lineages using Phytozome (https://phytozome-next.jgi.doe.gov/) (Goodstein *et al*., 2012), Onekp (https://db.cngb.org/onekp/) (Leebens-Mack *et al*., 2019) and NCBI. Protein sequences were aligned in Geneious (https://www.geneious.com) using MUSCLE (Edgar, 2004; Kearse *et al*., 2012), with alignment columns containing ≥50% gaps being removed. Bayesian phylogenetic inference was performed using MrBayes v3.2.7a through the CIPRES Science Gateway (https://www.phylo.org/) (Miller *et al*., 2010; Ronquist *et al*., 2012), with the default setting of two independent runs, each comprising four chains, for 2,000,000 generations, with trees sampled every 500 generations. The output tree was visualised and edited using Interactive Tree Of Life (iTOL) (https://itol.embl.de/) (Letunic & Bork, 2024).

### Plant mutagenesis and transformation

Mp*nia1* and Mp*nia2* mutants were generated using CRISPR/Cas9-mediated genome editing (Sugano *et al*., 2018). sgRNAs were designed using CRISPRdirect (https://crispr.dbcls.jp/) and cloned into the entry vector pMpGE_EN03 (Naito *et al*., 2015), followed by Gateway-mediated recombination into pMpGE010 or pMpGE011. The resulting constructs were introduced into *Marchantia polymorpha* by *Agrobacterium*-mediated thallus transformation (Kubota *et al*., 2013). Putative edited lines were genotyped by PCR amplification of the target loci followed by Sanger sequencing. Confirmed G1 lines were propagated through gemmae, and G2 plants were used for subsequent analyses. Mp*nia1 Mpnia2* double mutants were generated by targeting Mp*NIA2* in the Mp*nia1-5* background using the same approach.

For Mp*NIA1* complementation, a genomic fragment containing the 2 kb region upstream of Mp*NIA1* and the full Mp*NIA1* genomic sequence was cloned to generate the *_pro_* Mp*NIA1:* Mp*NIA1* construct. Synonymous nucleotide substitutions were introduced into the PAM sequence to prevent CRISPR/Cas9 recognition without altering the encoded amino acid sequence. The construct was introduced into the Mp*nia1-5* mutant using the same *Agrobacterium*-mediated thallus transformation method. Successfully transformed lines were verified by PCR genotyping and Sanger sequencing.

### Quantification of thallus area and gemma cup formation and assessment of rhizoid development

For thallus area measurements, five gemmae were plated per 100 × 100 × 20 mm square Petri dish containing 1× Johnson’s medium with 1.2% (w/v) agar. Plants were photographed at the indicated time points, and thallus area was quantified from the images using ImageJ.

For quantification of gemma cup formation, plants were grown under the same conditions and the number of gemma cups per plant was counted manually.

For visualisation of rhizoid growth, square Petri dishes were positioned vertically to allow rhizoids to extend along the agar surface.

### Nitrate reductase activity assay and nitrate-only medium

Nitrate reductase activity was measured following Takio *et al*. (1985), with several modifications. Middle-to-apical thallus tissue was excised from three- to four-week-old plants grown on Johnson’s medium and transferred to nitrate-only medium for 8 d at 22°C under LED illumination before extraction. Protein extracts were desalted using a Zeba spin desalting column (7 kDa MWCO), and NR activity was assayed in the presence of 400 μM NADPH and 20 μM FAD. Nitrite production was quantified by adding 1% (w/v) sulfanilamide and 0.02% (w/v) N-(1-naphthyl)ethylenediamine, and measuring the absorbance at 540 nm after 30 min of colour development.

Nitrate-only medium was modified from standard Johnson’s medium by removing all ammonium containing components and adding NaMoO₄, KH₂PO₄ and K₂SO₄ to compensate for the corresponding molybdenum, phosphate and sulphate sources lost through these modifications.

### RNA extraction, cDNA synthesis and RT–qPCR analysis

Total RNA from *Marchantia polymorpha* was extracted using TRIzol phase separation following Lu *et al*. (2024). For *in planta* T3SS gene expression analysis, plants were infiltrated with B728a or DC3000 at OD_600_ = 0.5, and infected tissue was collected at 6 h post-inoculation. Bacterial cells were then isolated from the plant tissue using the method described by Nobori and Tsuda (2018), followed by RNA extraction using the PureLink™ RNA Mini Kit (Invitrogen).

cDNA was synthesised using LunaScript® RT SuperMix (New England Biolabs) according to the manufacturer’s instructions. Quantitative PCR was performed on an Applied Biosystems real-time PCR system using SYBR™ Green Universal Master Mix (Applied Biosystems), with 1 μl cDNA template per reaction. Relative gene expression was calculated using the comparative Ct (2⁻^ΔΔCt^) method. *Marchantia* gene expression was normalised to Mp*APT*, whereas *Pseudomonas* gene expression was normalised to the reference genes *rpoD* and *recA*. Relative expression was calibrated to the indicated control sample. Primer sequences used in this study are provided in Supporting Information Table S1.

### RNA sequencing and transcriptomic analysis

Total RNA was extracted as described above. Library preparation and sequencing were performed by Novogene (Cambridge, UK) on an Illumina platform to generate 150-bp paired-end reads. The raw sequencing data have been submitted to the NCBI Sequence Read Archive (SRA) (https://www.ncbi.nlm.nih.gov/sra/PRJNA1253701).

Raw read quality assessment, trimming and transcript quantification were performed under Linux using FastQC, Trimmomatic and Salmon, respectively (Bolger *et al*., 2014; Patro *et al*., 2017). Transcript abundance was quantified against the *Marchantia polymorpha* MpTak_v6.1r2 mRNA reference (Montgomery *et al*., 2020). Differential expression analysis was performed in R using DESeq2 (Love *et al*., 2014). Genes with an adjusted P-value ≤ 0.001 and |log2 fold change| ≥ 1.5 were considered differentially expressed. Principal component analysis (PCA), heatmaps, UpSet plots and volcano plots were generated in R using the corresponding packages (Wickham & Sievert, 2009; Conway *et al*., 2017; Kolde, 2019). Genotype × treatment interactions were analysed using edgeR on the Galaxy platform (Robinson *et al*., 2010; Community, 2026). A difference-of-differences contrast was tested separately for B728a and DC3000, with interaction differentially expressed genes defined as FDR < 0.05 and |logFC| ≥ 1.

GO Biological Process enrichment analysis was performed using topGO with the weight01 algorithm and Fisher’s exact test (Alexa *et al*., 2006). Enriched GO terms were grouped into six semantic-similarity clusters and visualised as a semantic-similarity map using rrvgo (Sayols, 2023).

### Bacterial strains and plant infection assays

Wild type *Pseudomonas syringae* pv. *syringae* B728a-lux and the type III secretion deficient B728a Δ*hrcC* were kindly provided by Philip Carella (John Innes Centre, UK). *P. syringae* pv. *tomato* DC3000 and the type III secretion deficient DC3000 Δ*hrcC* were obtained from laboratory stocks (University of Edinburgh, UK). Bacterial strains were cultured on King’s B (KB) medium containing the appropriate antibiotics at 28°C.

For infection assays, three- to four-week-old *Marchantia polymorpha* plants grown on Johnson’s medium were detached from the nylon mesh and infiltrated with *Pseudomonas* suspensions using the syringe vacuum infiltration method described by Grenz *et al*. (2025). Bacteria grown in liquid KB medium were harvested during exponential growth (OD₆₀₀ = 0.2–0.8) and adjusted to 1 × 10⁶ colony-forming units (CFU) ml⁻¹ in 5 mM MgCl_2_.

To quantify bacterial populations, eight 4-mm-diameter thallus discs collected from multiple plants were put into a single tube. The discs were shaken at 170 rpm for 1 h in 5 mM MgCl₂ containing 0.1% (v/v) Silwet L-77. The resulting suspension was serially diluted and plated on KB agar supplemented with the appropriate antibiotics. Plates were incubated at 28°C for 1–2 d to allow colony development before counting.

### Electrolyte leakage assay

Electrolyte leakage was measured following Hatsugai and Katagiri (2018). Plants were vacuum infiltrated with *Pseudomonas syringae* pv. *syringae* B728a at 1 × 10⁶ CFU ml⁻¹. Five 4-mm-diameter thallus discs collected from different plants were incubated in 2 ml sterile water in a 12-well tissue culture plate at 22°C. Conductivity was measured at the indicated time points using a compact conductivity meter (LAQUAtwin-EC-33; Horiba Scientific).

### ROS production

To measure ROS production, 4-mm-diameter thallus discs from multiple 3-week-old plants were cut and incubated overnight in 100 μL sterile water in a 96-well plate. The following day, the water was replaced with a reaction solution containing 1 μM L-012, 10 μg/mL horseradish peroxidase (HRP), and 1 μM N-acetylchitohexaose (GN6). Luminescence was recorded using a Tecan Infinite M200 Pro plate reader for 30 min at 1 min intervals.

### DAB staining assay

Hydrogen peroxide accumulation was visualised by 3,3′-diaminobenzidine (DAB) staining following Daudi and O’brien (2012). DAB staining was performed under mock conditions or at 2 d after B728a infection.

### Apoplastic wash fluid preparation, characterisation and bacterial growth assays

Apoplastic wash fluid (AWF) was extracted using the infiltration–centrifugation method developed by O’Leary *et al*. (2014), with minor modifications. Approximately three-week-old *Marchantia polymorpha* plants were infiltrated with sterile water and gently blotted dry with paper towels to remove excess surface liquid. Plants were then transferred to a 20 ml needleless syringe inserted into a 50 ml centrifuge tube and centrifuged at 800 × *g* for 10 min to collect the AWF. The recovered AWF was further clarified by centrifugation at 13,000 rpm for 10 min to remove cellular debris.

Cytosolic contamination was assessed by measuring NAD-dependent malate dehydrogenase (MDH) activity following (Höhner *et al*., 2021). Relative MDH activity in the AWF was calculated as a percentage of the activity measured in the corresponding total crude plant extract, and samples with values below 3% were used for subsequent analyses. AWF samples were stored at −80°C until further use.

The pH of AWF was measured directly using a Orionstar A111 benchtop pH meter equipped with a semi-micro pH probe (Fisherbrand FB68801). Total phenolic content in AWF was quantified using the Folin–Ciocalteu assay following Ainsworth and Gillespie (2007). Briefly, 100 μL of sample was mixed with 200 μL of 10% (v/v) Folin–Ciocalteu reagent, then 800 μL of 700 mM Na₂CO₃ was added. Reactions were incubated at room temperature for 2 h, and absorbance was measured at 765 nm using a spectrophotometer. A gallic acid dilution series was used to generate a standard curve, and total phenolic content was calculated from this curve and reported as mg gallic acid equivalents (GAE) per mL extract (mg GAE/mL).

*In vitro* bacterial growth was monitored using a microplate growth-curve assay adapted from Rogan *et al*. (2024). Bacteria in exponential growth phase (OD₆₀₀ = 0.2–0.8) were washed and resuspended in 5 mM MgCl₂ to OD₆₀₀ = 0.1. Filter sterilised AWF (90 μl) was mixed with 10 μl bacterial suspension in a 96-well plate. For pH manipulation experiments, HCl was used to acidify Tak-1 AWF to the pH of Mp*nia1* AWF, and NaOH was used to adjust Mp*nia1* AWF to the pH of Tak-1 AWF. Plates were incubated at 28°C in a Tecan Infinite M200 Pro plate reader, with 10 min shaking every hour. Bacterial growth was monitored by measuring OD₆₀₀ every 2 h for 24 h.

### Statistical assay

Data are presented as mean ± standard deviation (SD), with sample sizes and replicate definitions provided in the corresponding figure legends. Technical replicates were averaged before statistical analysis. Statistical analyses were performed in R. Comparisons between two groups were performed using an unpaired two-tailed Student’s t-test. Comparisons among three or more groups were performed using one-way analysis of variance (ANOVA), followed by Tukey-adjusted multiple comparisons. CFU values were log_10_-transformed before analysis. For RT–qPCR experiments, statistical analyses were performed on ΔCt values, while relative expression is presented as 2^−ΔΔCt^. Differences were considered statistically significant at P < 0.05.

Additional experimental methods are provided in Supporting Information Methods S1.

## Results

To identify nitrate reductase (NR) homologues in *Marchantia polymorpha*, reciprocal BLAST searches were performed using the *Arabidopsis thaliana* NIA1 (AtNIA1) and NIA2 (AtNIA2) protein sequences as queries. Mp2g10860 and Mp5g08490 were the two highest scoring candidates and were designated as MpNIA1 and MpNIA2, respectively. Consistent with the BLAST results, phylogenetic analysis of plant nitrate reductases showed that MpNIA1 and MpNIA2 grouped with other bryophyte NR homologues, indicating a close evolutionary relationship with bryophyte nitrate reductases (Fig. 1a).

**Fig 1.**
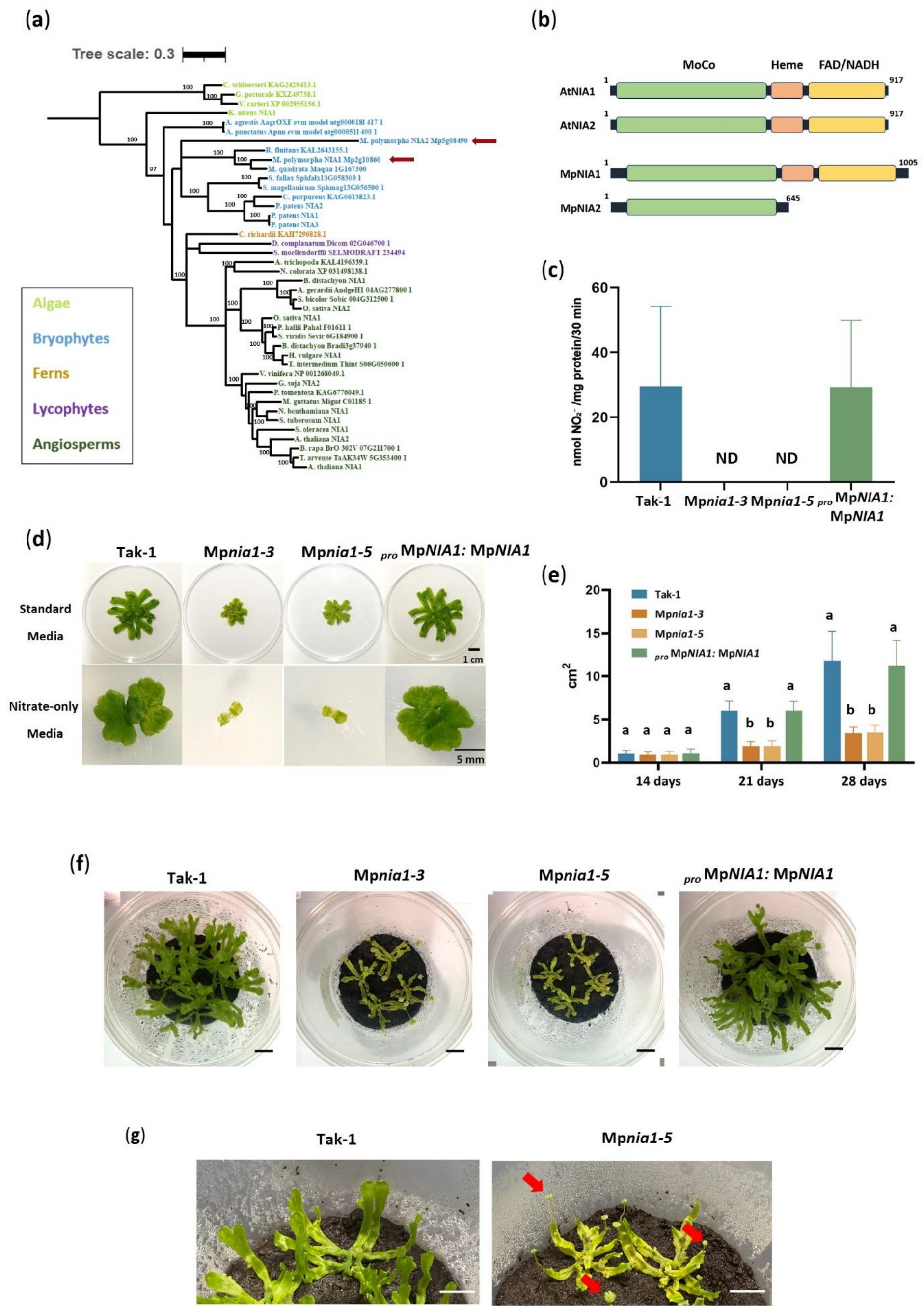
Mp*NIA1* encodes the major nitrate reductase required for normal growth and development in *Marchantia polymorpha*. (a) Bayesian phylogenetic analysis of nitrate reductase (NR) proteins from representative green plant lineages. Posterior probability values > 95% are shown at nodes. Taxa are colour coded by lineage, and the *Marchantia polymorpha* NR homologues MpNIA1 (Mp2g10860) and MpNIA2 (Mp5g08490) are indicated by red arrows. (b) Schematic representation of the domain architecture of the *Arabidopsis thaliana* NR proteins and *Marchantia polymorpha* NR homologues, showing the conserved molybdenum cofactor (MoCo)-binding catalytic domain (MoCo), cytochrome b5 heme-binding domain (Heme), and FAD/NAD(P)H reductase domain. (c) Nitrate reductase activity in Tak-1, Mp*nia1-3*, Mp*nia1-5*, and the complemented Mp*nia1-5*/_*pro*_Mp*NIA1*: Mp*NIA1* line grown on nitrate-only medium. Activity was quantified using an *in vitro* NR assay by measuring nitrite (NO_2_^−^) production and is expressed as nmol NO_2_^−^ mg⁻¹ protein 30 min⁻¹. Data are presented as means ± SD from three independent experiments, each comprising four biological replicates per genotype. Values below the detection limit are indicated as ND. (d) Top: 28-day-old gemmalings of Tak-1, Mp*nia1-3*, Mp*nia1-5*, and the Mp*NIA1* complemented line grown on Johnson’s medium. Bottom: 14-day-old gemmalings of the same genotypes grown on nitrate-only medium. (e) Thallus area of Tak-1, Mp*nia1-3*, Mp*nia1-5*, and the Mp*NIA1* complemented line at 14, 21, and 28 d after gemma plating. Thallus area was quantified from images using ImageJ. Data are presented as means ± SD from three independent experiments, each comprising 10 biological replicates per genotype. Statistical significance was determined within each time point by one-way ANOVA followed by Tukey’s HSD test. Groups not sharing a letter are significantly different (P < 0.05). (f) 40-day-old Tak-1, Mp*nia1-3*, Mp*nia1-5*, and the Mp*NIA1* complemented line grown on sterilised soil in plastic containers under supplementary far-red light. Scale bar = 1 cm. (g) Close-up views of 28-day-old Tak-1 and Mp*nia1-5* plants grown under the same conditions. Antheridiophores are indicated by red arrows. Scale bar = 1 cm.

Further domain analysis revealed a clear difference between the two candidates. MpNIA1 displayed the canonical domain architecture of plant NRs, whereas the predicted MpNIA2 protein was considerably shorter and lacked detectable cytochrome b5 heme-binding and FAD/NAD(P)H reductase domains (Fig. 1b). These domains form part of the electron transfer pathway and are considered essential for NR activity (Campbell, 1999). Moreover, analysis of publicly available expression datasets showed that Mp*NIA1* was expressed throughout thallus development and was induced by NaCl treatment, whereas Mp*NIA2* transcript abundance remained comparatively low (Fig. S1) (Kawamura *et al*., 2022). Together, these analyses identified MpNIA1 as the stronger candidate for a functional nitrate reductase in *M. polymorpha*.

Using CRISPR–Cas9, two independent Mp*nia1* mutant alleles, Mp*nia1-3* and Mp*nia1-5*, were generated using different sgRNAs and confirmed by sequencing (Fig. S2) (Sugano *et al*., 2014). NR activity was undetectable in both mutant alleles (Fig. 1c), and both mutants failed to grow when nitrate was supplied as the sole nitrogen source, suggesting an indispensable role for MpNIA1 in nitrate-dependent growth (Fig. 1d).

Compared with Tak-1, Mp*nia1* mutants exhibited stunted vegetative growth (Fig. 1d). At day 14, its thallus area was still comparable to that of Tak-1, but growth was strongly reduced thereafter, reaching only approximately one-third of the Tak-1 area by day 21 and largely ceasing by day 28 (Fig. 1e). Under standard growth conditions, Mp*nia1* mutants displayed a yellowish phenotype, accompanied by significantly reduced chlorophyll a and b contents (Fig. S3a). Mp*nia1* plants also produced substantially fewer gemma cups, and this reduction persisted after normalisation to thallus area (Fig. S3b). In addition, mutants developed fewer and shorter rhizoids, although the contribution of reduced overall plant size to this phenotype could not be excluded (Fig. S3c). Despite these external morphological defects, transverse sections revealed no obvious abnormalities in overall tissue structure and organization in the mutant (Fig. S3d). When grown under far-red light to induce sexual reproduction, Mp*nia1* mutants continued to exhibit growth defects but developed antheridiophores (male reproductive structures) earlier than Tak-1 (Fig. 1f,g)

To verify that the observed phenotypes resulted from loss of Mp*NIA1* rather than off-target CRISPR effects, a complementation construct expressing Mp*NIA1* under its native promoter and carrying synonymous substitutions in the PAM sequence to prevent further CRISPR/Cas9 targeting was introduced into Mp*nia1-5*. The resulting complemented line Mp*nia1-5 _pro_*Mp*NIA1:*Mp*NIA1* is hereafter referred to as *_pro_*Mp*NIA1:*Mp*NIA1* or simply the complemented line. The complemented line fully rescued the growth and developmental defects of Mp*nia1-5* (Fig. 1c-g), indicating that loss of Mp*NIA1* was responsible for these phenotypes. Together, these results demonstrate that MpNIA1 accounts for the predominant NR activity in *M. polymorpha*, is required for nitrate-dependent growth, and contributes to normal vegetative growth and reproductive timing.

The function of MpNIA2 was investigated using two independent Mp*nia2* mutant alleles generated using the same CRISPR–Cas9 approach (Fig. S4a-c). Both Mp*nia2* alleles retained wild type levels of NR activity and grew normally when nitrate was supplied as the sole nitrogen source (Fig. 2a,b). Moreover, under standard growth conditions, no visible phenotype was detected during either vegetative or reproductive development (Fig. 2a,c), indicating that loss of Mp*NIA2* does not substantially affect plant growth or development under these conditions. To test whether MpNIA1 and MpNIA2 function redundantly, Mp*NIA2* was knocked out in the Mp*nia1-5* background to generate double mutant lines (Fig. S4d,e). These double mutants also failed to grow on nitrate-only medium and showed pronounced growth defects (Fig. 2a,c). However, none of these phenotypes were more severe than those observed in Mp*nia1-5*. Together, these results indicate that MpNIA1 provides the predominant functional NR activity in *M. polymorpha*, whereas MpNIA2 makes little or no detectable contribution to NR activity or normal growth under the conditions tested.

**Fig. 2.**
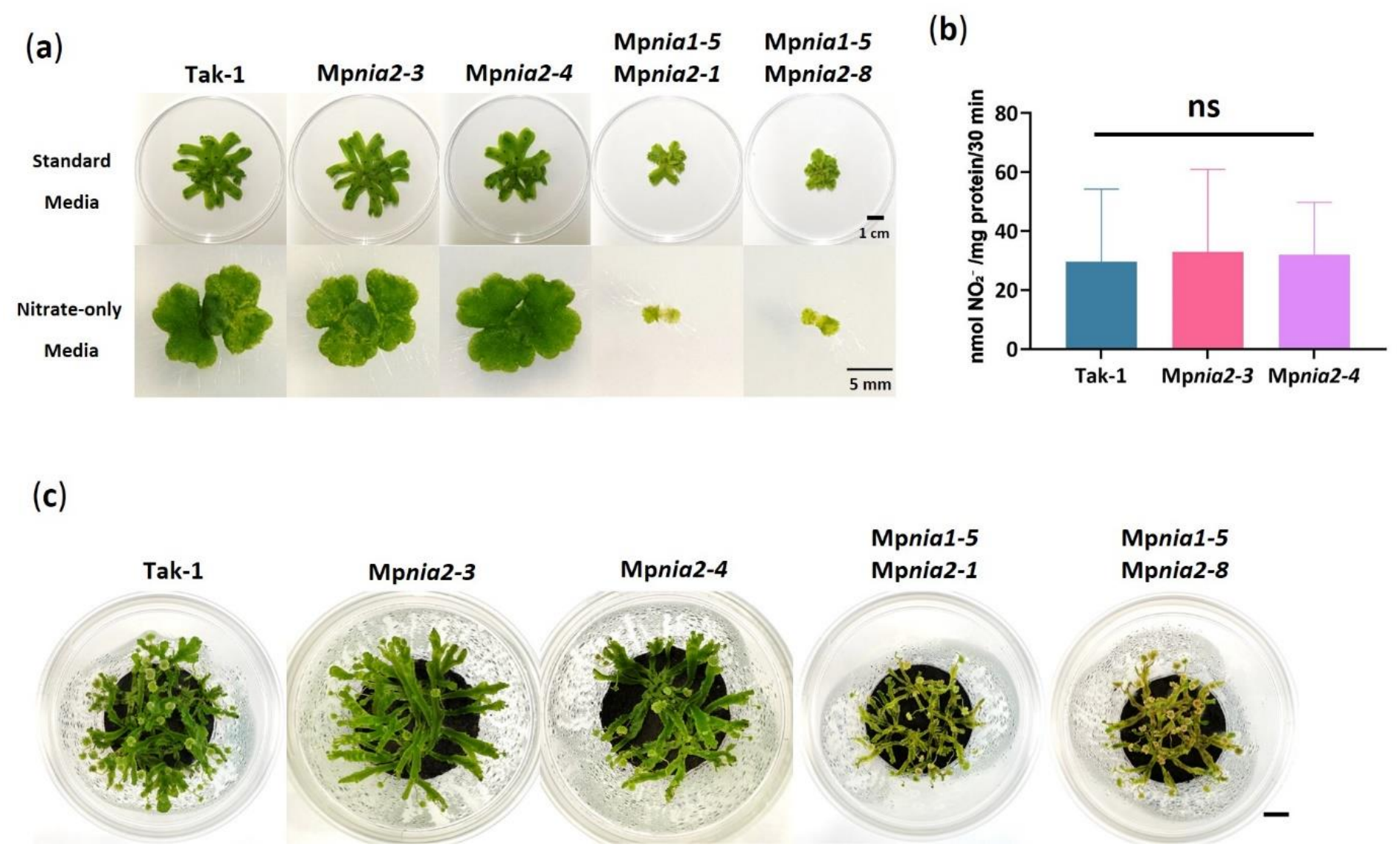
Loss of Mp*NIA2* does not affect nitrate reductase activity or development. (a) Top: 28-day-old gemmalings of Tak-1, Mp*nia2-3*, Mp*nia2-4*, Mp*nia1-5* Mp*nia2-1* and Mp*nia1-5* Mp*nia2-8* grown on Johnson’s medium. Bottom: 14-day-old gemmalings of the same genotypes grown on nitrate-only medium. (b) Nitrate reductase activity in Tak-1, Mp*nia2-3*, and Mp*nia2-4* grown on nitrate-only medium. Activity was quantified using an *in vitro* NR assay by measuring nitrite (NO₂^⁻^) production and is expressed as nmol NO₂^⁻^ mg⁻¹ protein 30 min⁻¹. Data are presented as means ± SD from three independent experiments, each comprising four biological replicates per genotype. (c) 40-day-old Tak-1, Mp*nia2-3*, Mp*nia2-4*, Mp*nia1-5* Mp*nia2-1* and Mp*nia1-5* Mp*nia2-8* grown on sterilised soil in plastic containers under supplementary far-red light. Scale bar = 1 cm.

To investigate the role of nitrate reductase during *Marchantia* immunity, two well-characterised *Pseudomonas syringae* strains, pv. *syringae* B728a and pv. *tomato* DC3000, were used for infection assays. B728a is highly virulent in *M. polymorpha*, causing severe tissue damage within three days following vacuum infiltration (Fig. 3a) (Grenz *et al*., 2025). However, Mp*nia1* mutants developed markedly milder disease symptoms. At 3 dpi, Mp*nia1* thalli remained largely intact, with no obvious tissue collapse, whereas Tak-1 thalli showed extensive darkening and necrosis (Fig. 3a). Consistent with this phenotype, electrolyte leakage increased in Tak-1 from 2 dpi onwards, whereas no increase was detected in Mp*nia1* at 2 dpi and leakage remained significantly lower at 3 dpi, indicating substantially reduced host cell death (Fig. 3b). The complemented line restored the Tak-1-like phenotype, confirming that the reduced cell death was associated with loss of Mp*NIA1* (Fig. 3a,b). A similar difference was observed following local toothpick inoculation with B728a. By 2 dpi, Tak-1 showed extensive tissue deterioration, whereas Mp*nia1* remained largely green apart from the inoculation site (Fig. S5a).

**Fig 3.**
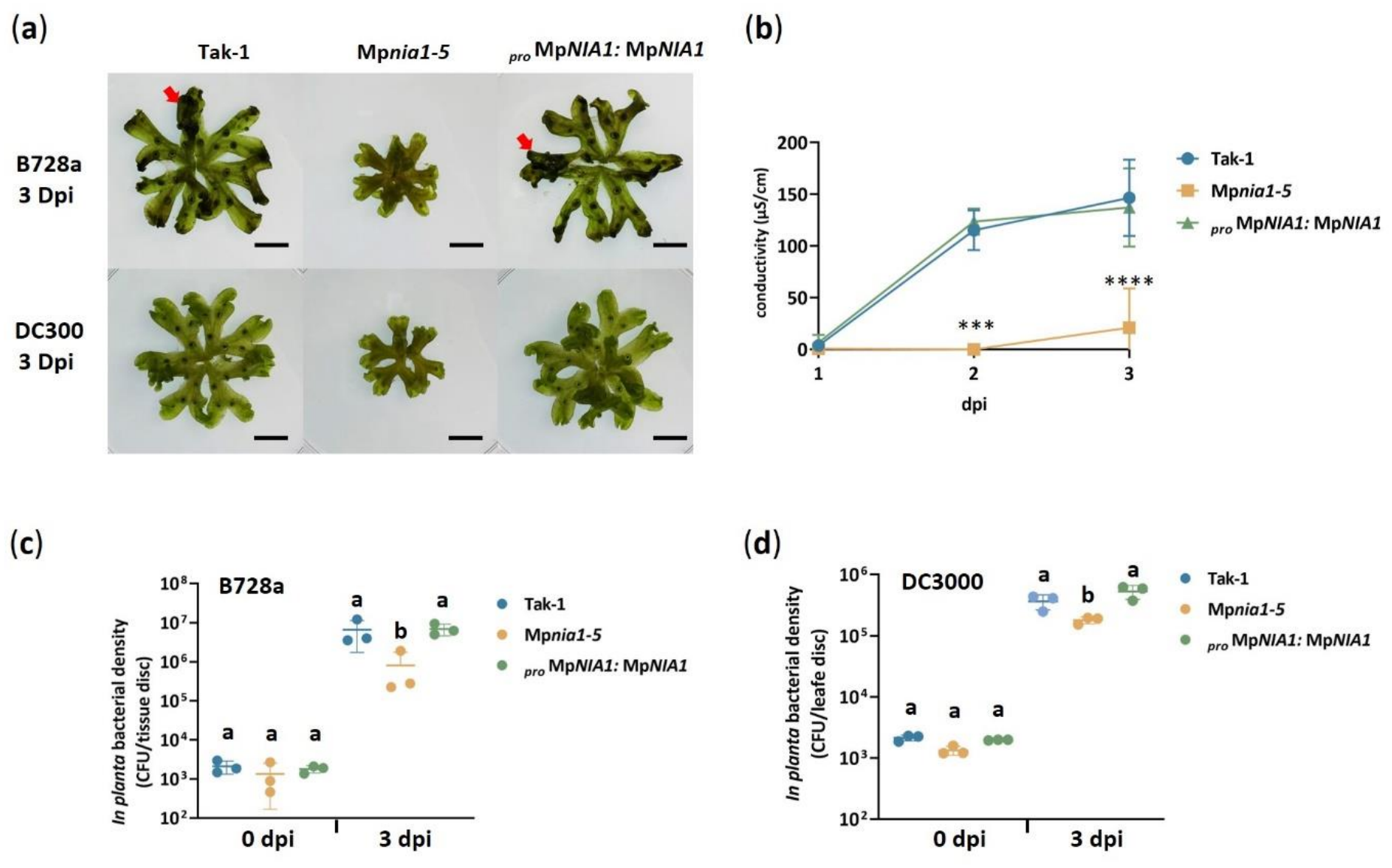
Loss of Mp*NIA1* restricts *Pseudomonas* growth and reduces B728a-induced host cell death. (a) Representative disease symptoms of Tak-1, Mp*nia1-5*, and the Mp*NIA1* complemented line at 3 dpi after vacuum infiltration with *Pseudomonas syringae* pv. *syringae* B728a or *P. syringae* pv. *tomato* DC3000. Areas of necrotic tissue are indicated by red arrows. Scale bars = 1 cm. (b) Conductivity (µS cm⁻¹) of Tak-1, Mp*nia1-5*, and the Mp*NIA1* complemented line was measured at 1, 2, and 3 dpi after B728a infection using an electrolyte leakage assay to quantify cell death. Data are presented as means ± SD from three independent experiments, each comprising three biological replicates per genotype. Statistical significance was determined separately at each time point by one-way ANOVA followed by Tukey’s HSD test. ***P < 0.001; ****P < 0.0001. (c) *In planta* bacterial growth of B728a in Tak-1, Mp*nia1-5*, and the Mp*NIA1* complemented line at 0 and 3 dpi after vacuum infiltration, quantified by colony-forming unit (CFU) counting from tissue discs. Data are presented as means ± SD from three independent experiments, with each point representing the mean of six biological replicates. CFU values were log₁₀-transformed before statistical analysis. Statistical significance was determined separately at each time point by one-way ANOVA followed by Tukey’s HSD test. Groups not sharing a letter are significantly different (P < 0.05). (d) *In planta* bacterial growth of DC3000 at 0 and 3 dpi after vacuum infiltration, quantified by colony-forming unit (CFU) counting from tissue discs. Data and statistical analysis are as described in (c).

Bacterial accumulation following vacuum infiltration was quantified by CFU counting. At 3 dpi, Mp*nia1* contained significantly lower B728a populations than Tak-1, with bacterial level reduced by approximately one order of magnitude, and this reduction was restored to wild type levels by MpNIA1 complementation (Fig. 3c). Bacterial accumulation was also independently quantified using the luminescence signal, since the B728a strain used in this study is bioluminescent due to the *lux* reporter gene it carries. Luminescence measurements over the infection time course showed the same trend, with substantially lower bacterial accumulation in Mp*nia1* from 1 dpi onwards (Fig. S5b).

To determine whether this phenotype was specific to B728a, infections were repeated with DC3000, which is also virulent in *M. polymorpha* but causes relatively milder disease symptoms than B728a (Gimenez-Ibanez *et al*., 2019). At 3 dpi, both Tak-1 and Mp*nia1* showed characteristic chlorotic symptoms (Fig. 3a). Nevertheless, Mp*nia1* again accumulated significantly fewer bacteria than Tak-1, although the difference was smaller than that observed with B728a (Fig. 3d). Together, these results indicate enhanced resistance of Mp*nia1* to both *Pseudomonas* strains, supported by reduced bacterial accumulation in both infections and, during B728a infection, markedly reduced disease symptoms and host cell death.

To determine whether MpNIA2 contributes to plant immunity, the two Mp*nia2* mutant alleles were also infected with B728a and DC3000 using the same vacuum infiltration method. No visible differences in disease symptoms were observed between Tak-1 and the mutants, and bacterial populations reached similar levels in all genotypes (Fig. S6). These results suggest that MpNIA2 does not contribute substantially to resistance against either strain.

To investigate whether the enhanced resistance of Mp*nia1* was associated with altered pattern-triggered immunity (PTI), the expression of PTI responsive genes was first examined. The expression levels of Mp*WRKY22*, Mp*RBOH1* and Mp*CML42*, three established PTI-responsive genes in *M. polymorpha* (Gimenez-Ibanez *et al*., 2019; Chu *et al*., 2023), were measured before and after infection with B728a Δ*hrcC* or DC3000 Δ*hrcC* to minimise the influence of T3SS-delivered effectors on PTI responses. Across three independent biological replicates, all three genes consistently showed lower expression in Mp*nia1* both basally and after infection, while retaining a comparable fold induction relative to their respective basal levels (Fig. 4a).

**Fig. 4.**
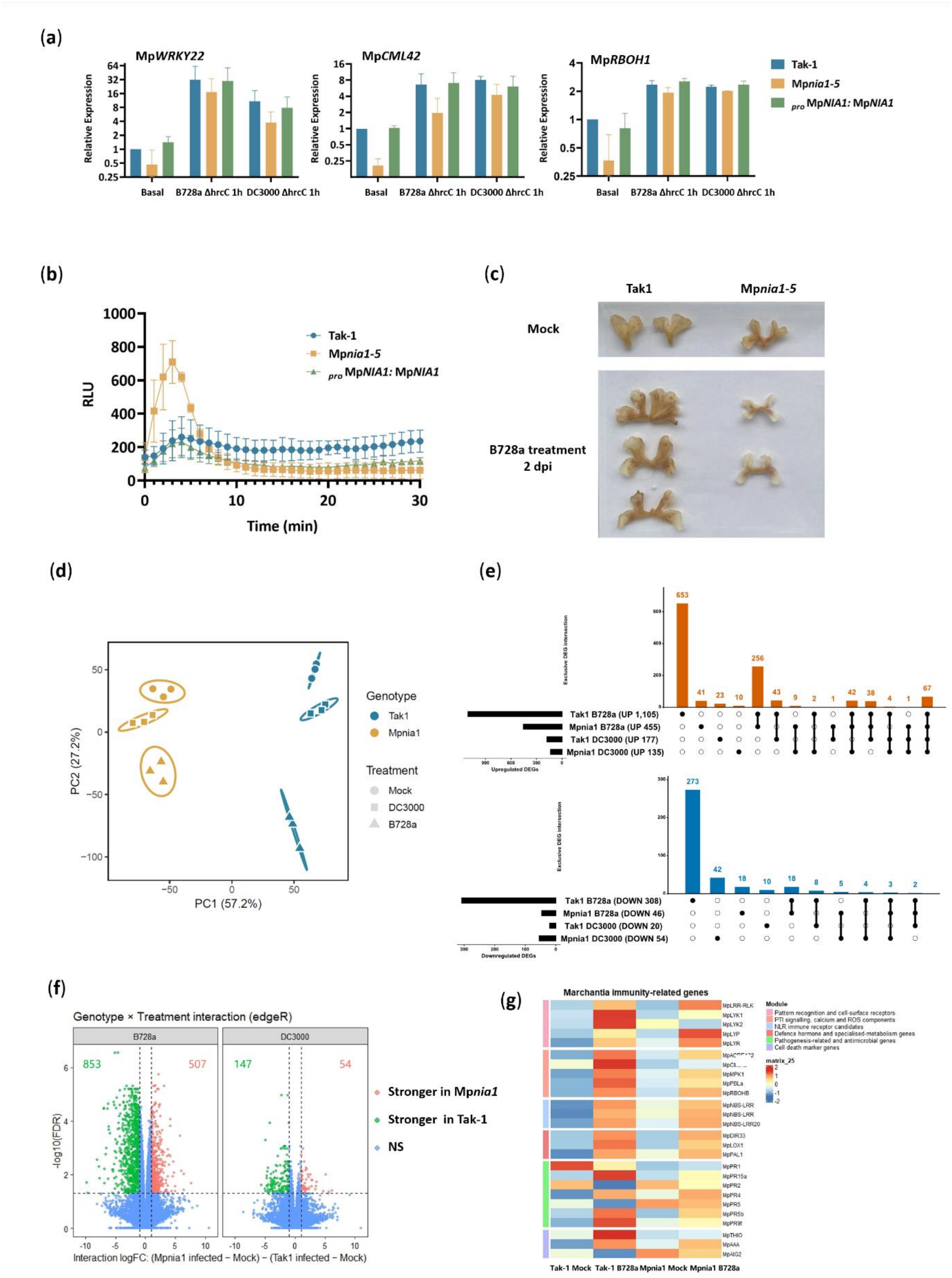
Enhanced resistance in Mp*nia1* is not associated with a broadly stronger immune response. (a) RT-qPCR analysis of Mp*WRKY22*, Mp*CML42*, and Mp*RBOH1* expression in Tak-1, Mp*nia1-5*, and the Mp*NIA1* complemented line under basal conditions or at 1 h after infection with B728a Δ*hrcC* or DC3000 Δ*hrcC*. Expression is shown relative to basal Tak-1, which was set to 1. Data are presented as means ± SD from three independent biological replicates. Reduced expression in Mp*nia1-5* relative to Tak-1 was consistently observed across all three biological replicates. (b) Reactive oxygen species (ROS) production in thallus discs from Tak-1, Mp*nia1-5*, and the Mp*NIA1* complemented line treated with N-acetylchitohexaose (GN6). Luminescence is expressed as relative light units (RLU). Data are presented as means ± SD from four independent experiments, each comprising three biological replicates per genotype. (c) Hydrogen peroxide accumulation in Tak-1 and Mp*nia1-5* visualised by 3,3′-diaminobenzidine (DAB) staining 2 d after mock treatment or B728a infection. Brown staining indicates H₂O₂ accumulation. (d) Principal component analysis (PCA) plot illustrating expression data from Tak-1 and Mp*nia1-5* after mock, DC3000, or B728a treatment. Each point represents one biological replicate, with colour indicating genotype and symbol indicating treatment. Ellipses show the 95% confidence region for each condition. (e) UpSet plots showing overlapping sets of upregulated (top) and downregulated (bottom) genes during DC3000 and B728a treatment in Tak-1 and Mp*nia1-5*, relative to the corresponding mock controls. Columns containing a single filled dot indicate DEGs unique to the corresponding comparison, whereas connected filled dots indicate DEGs shared exclusively among the indicated comparisons. DEGs were defined by adjusted P ≤ 0.001 and |log₂FC| ≥ 1.5. (f) Volcano plots showing differences in transcriptional responses between Tak-1 and Mp*nia1-5* after accounting for basal expression differences under mock conditions. Interaction logFC was calculated as (infected − mock) Mp*nia1-5* − (infected − mock) Tak-1. Interaction DEGs were identified using thresholds of FDR < 0.05 and |logFC| ≥ 1, with green indicating genes showing a stronger response in Tak-1 and red indicating genes showing a stronger response in Mp*nia1-5*. (g) Heatmap of selected *Marchantia* immunity-related genes in Tak-1 and Mp*nia1-5* under mock and B728a-treated conditions. Genes are arranged by functional module with the colour scale represents row-scaled Z-scores calculated from mean variance-stabilised expression values across three biological replicates per condition.

Rapid ROS production was measured in each genotype after treatment with N-acetylchitohexaose (GN6), a chitin-derived hexameric oligosaccharide that triggers PTI-associated ROS production in *M. polymorpha* (Chu *et al*., 2023). Mp*nia1* displayed an earlier and stronger ROS burst than Tak-1 (Fig. 4b). However, subsequent DAB staining revealed a contrasting pattern of H₂O₂ accumulation, with Mp*nia1* showing slightly higher basal levels than Tak-1 but lower accumulation after B728a infection (Fig. 4c). As a result, the enhanced rapid ROS burst in Mp*nia1* was not accompanied by increased sustained H₂O₂ accumulation during infection and did not reflect a uniformly stronger oxidative immune response. Combined with the lower absolute expression of PTI-responsive genes, these results indicate altered PTI-associated responses in Mp*nia1* but do not support broadly enhanced PTI as the basis of its increased resistance.

To investigate the mechanisms underlying the enhanced resistance of Mp*nia1* to *Pseudomonas*, RNA-seq was performed on Tak-1 and Mp*nia1* plants after mock, DC3000, or B728a treatment. Principal component analysis (PCA) showed a clear separation between Tak-1 and Mp*nia1*, primarily along PC1, suggesting that genotype was the major source of transcriptomic variation. Treatment also contributed to sample separation, with B728a producing a larger shift from mock than DC3000, consistent with the more severe disease phenotype caused by B728a (Fig. 4d). A similar pattern was also observed in the hierarchical clustering of the 1,000 most variable genes, with samples grouped primarily by genotype and secondarily by treatment (Fig. S7).

Further UpSet analysis revealed that B728a induced substantially more genes in Tak-1 (1,105) than in Mp*nia1* (455). Most genes induced in Mp*nia1* were also induced in Tak-1 (403 of 455), whereas 653 genes were uniquely upregulated in Tak-1 following B728a infection (Fig. 4e). In contrast, considerably fewer genes were downregulated following infection, with relatively limited overlap among the four contrasts (Fig. 4e). To account for basal transcriptional differences between the genotypes and identify responses specifically altered by infection, a genotype × treatment interaction analysis was therefore performed. For both B728a and DC3000, more interaction DEGs showed a greater infection-induced change in Tak-1 than in Mp*nia1*, further supporting a comparatively milder transcriptional response in Mp*nia1* (Fig. 4f). The differential expression results for the RNA-seq comparisons are provided in Supporting Information Table S2.

To focus specifically on the immune transcriptional response, a set of immunity-related genes was selected and their expression was compared between Tak-1 and Mp*nia1* under mock and B728a-treated conditions. Overall, most of the selected immunity-related genes showed higher expression in Tak-1 than in Mp*nia1* following B728a infection, suggesting that the enhanced resistance of Mp*nia1* is not accompanied by broadly stronger immunity-related transcription (Fig. 4g). Together, Mp*nia1* showed altered but not consistently stronger PTI outputs, a less extensive infection-induced transcriptional response, and generally lower expression of immunity-related genes, arguing against widely enhanced immune activation as the basis of its increased resistance.

Given the distinct growth and developmental defects of Mp*nia1* and the strong genotype separation observed in the PCA, we hypothesised that altered host physiology in Mp*nia1* might create an environment less permissive for bacterial proliferation. GO enrichment analysis of genes upregulated in Mp*nia1* relative to Tak-1 under mock conditions identified several nitrate- and nitrite-related terms, consistent with disruption of nitrogen metabolism following loss of Mp*NIA1*. More interestingly, enrichment of “regulation of intracellular pH” and “proton export across the plasma membrane” suggested altered proton and pH homeostasis, whereas enrichment of “L-phenylalanine catabolic process” and “polyketide biosynthetic process” pointed to reprogramming of phenolic-related metabolism (Fig. 5a). Based on these observations, pH and phenolic content were subsequently measured to determine whether these properties differed between Mp*nia1* and Tak-1.

**Fig 5.**
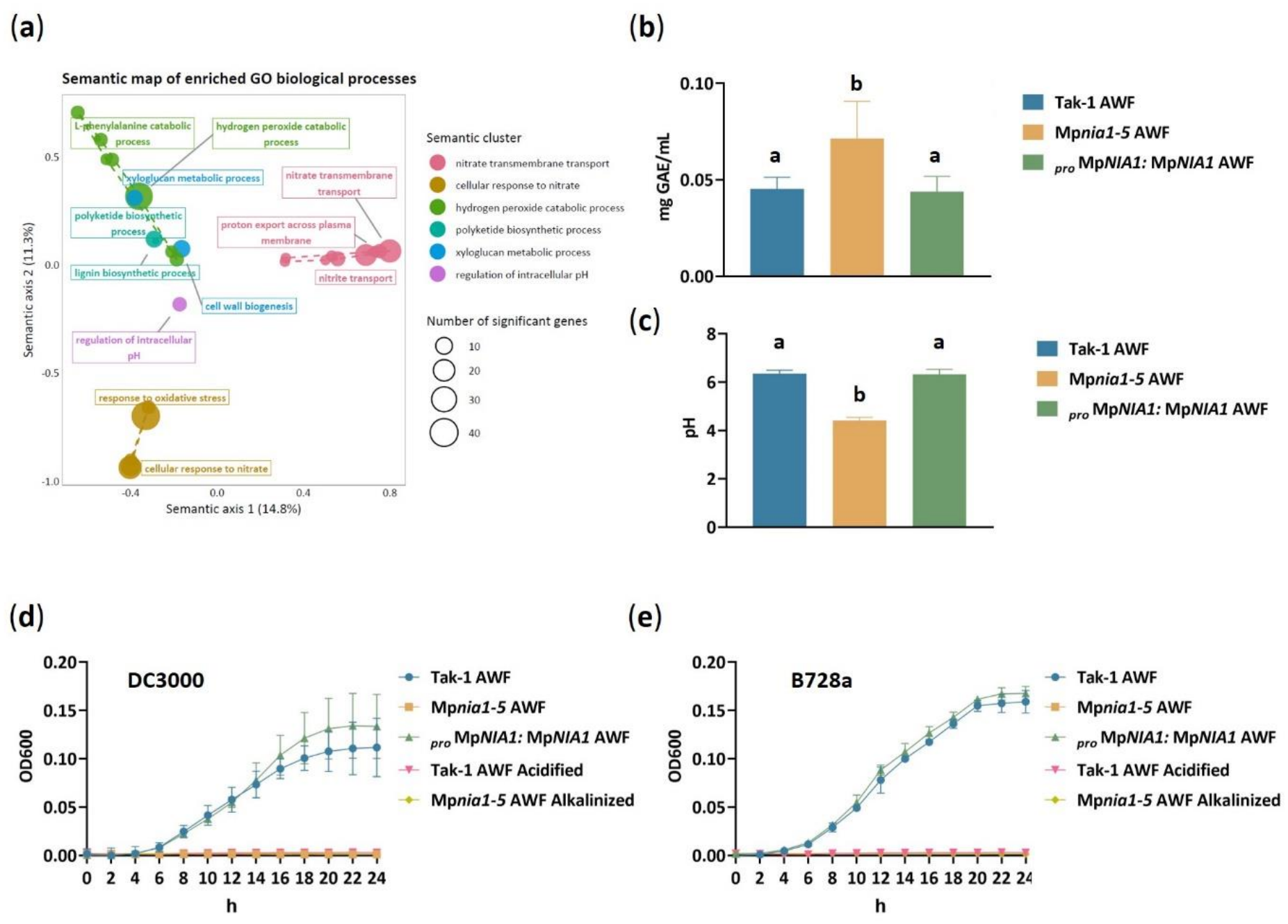
The altered apoplastic environment in Mp*nia1* restricts *Pseudomonas* growth. (a) Semantic similarity map of enriched Gene Ontology (GO) biological processes among upregulated DEGs (adjusted P ≤ 0.001 and log₂FC ≥ 1.5) in Mp*nia1-5* relative to Tak-1 under mock conditions. Colours indicate semantic clusters, and circle size represents the number of significant genes associated with each GO term. Representative GO terms are shown, and each semantic cluster was named according to its representative term. (b) Total phenolic content in apoplastic washing fluid (AWF) from Tak-1, Mp*nia1-5*, and the Mp*NIA1* complemented line, quantified using the Folin–Ciocalteu assay and expressed as mg gallic acid equivalents per mL (mg GAE mL⁻¹). Data are presented as means ± SD from three independent experiments, each comprising four biological replicates per genotype. Statistical significance was determined by one-way ANOVA followed by Tukey’s HSD test. Groups not sharing a letter are significantly different (P < 0.05). (c) pH of AWF from Tak-1, Mp*nia1-5*, and the Mp*NIA1* complemented line. Data are presented as means ± SD from three independent AWF preparations, each obtained from a separate batch of plants. Statistical significance was determined by one-way ANOVA followed by Tukey’s HSD test. Groups not sharing a letter are significantly different (P < 0.05). (d, e) Growth *of Pseudomonas syringae* pv. *tomato* DC3000 (d) and *P. syringae* pv. *syringae* B728a (e) in AWF from Tak-1, Mp*nia1-5*, and the Mp*NIA1* complemented line, as well as Tak-1 AWF acidified to the Mp*nia1-5* AWF pH and Mp*nia1-5* AWF alkalinised to the Tak-1 AWF pH. Bacterial growth was monitored by OD₆₀₀ over 24 h. Data are presented as means ± SD from three independent biological AWF preparations, each measured with four technical replicate wells.

Because *Pseudomonas* primarily proliferates in the apoplast (Rico & Preston, 2008), apoplastic washing fluid (AWF) was collected from each genotype using an infiltration–centrifugation method, with cytoplasmic contamination assessed before further analysis (Fig. S8a). Compared with Tak-1, Mp*nia1* AWF contained significantly higher total phenolic content and showed a sharp decrease in pH, from approximately 6.3 in Tak-1 to 4.4 in Mp*nia1*, corresponding to an approximately 80-fold higher proton concentration (Fig. 5b,c). Similar differences were also observed in whole tissue crude extracts (CE), in which Mp*nia1* showed higher phenolic content and lower pH than Tak-1 (Fig. S8b,c). The altered pH and phenolic content of AWF and CE were restored to Tak-1 levels in the complemented line, indicating that these differences were due to loss of Mp*NIA1*.

To directly test whether the altered Mp*nia1* apoplastic environment affected bacterial growth, AWF from different genotypes was used as the growth medium and proliferation of DC3000 and B728a was monitored for 24 h. AWF from Tak-1 and the complemented line supported typical bacterial growth, whereas neither *Pseudomonas* strain showed detectable growth in Mp*nia1* AWF, demonstrating that the Mp*nia1* apoplastic environment is strongly restrictive to bacterial growth (Fig. 5d,e). This restrictive effect was also observed in whole tissue crude extracts, although it was less consistent between bacterial strains. DC3000 proliferated more slowly and reached a lower maximum density in Mp*nia1* crude extract, whereas B728a showed only a transient reduction in growth at 16–18 h (Fig. S8d,e).

To determine whether the lower pH contributed to this restriction, Tak-1 AWF was acidified to the pH of Mp*nia1* AWF, which completely abolished bacterial proliferation. However, increasing the pH of Mp*nia1* AWF to the Tak-1 level did not restore bacterial growth (Fig. 5d,e), indicating that low pH is an important contributor to growth restriction but is unlikely to be the only factor involved.

The type III secretion system (T3SS) is essential for *Pseudomonas* virulence in *Marchantia* (Grenz *et al*., 2025), and T3SS gene expression is known to respond to host-associated environmental cues (van Dijk *et al*., 1999; O’Malley & Anderson, 2021). Given this environmental responsiveness, the substantial differences in the apoplastic environment between Tak-1 and Mp*nia1* raised the possibility that T3SS regulation might also be affected. The expression of representative T3SS-associated genes was therefore measured during infection. In B728a isolated from Mp*nia1*, all four T3SS-associated genes consistently showed lower expression than in bacteria isolated from Tak-1, with three of the four genes showing significant differences (Fig. 6a). This reduction was rescued by Mp*NIA1* complementation, with T3SS-associated gene expression returning to Tak-1 levels. A similar pattern was observed for DC3000, with all four T3SS-associated genes consistently showing lower expression in Mp*nia1*, although only *hrpA1* differed significantly (Fig. 6b).

**Fig 6.**
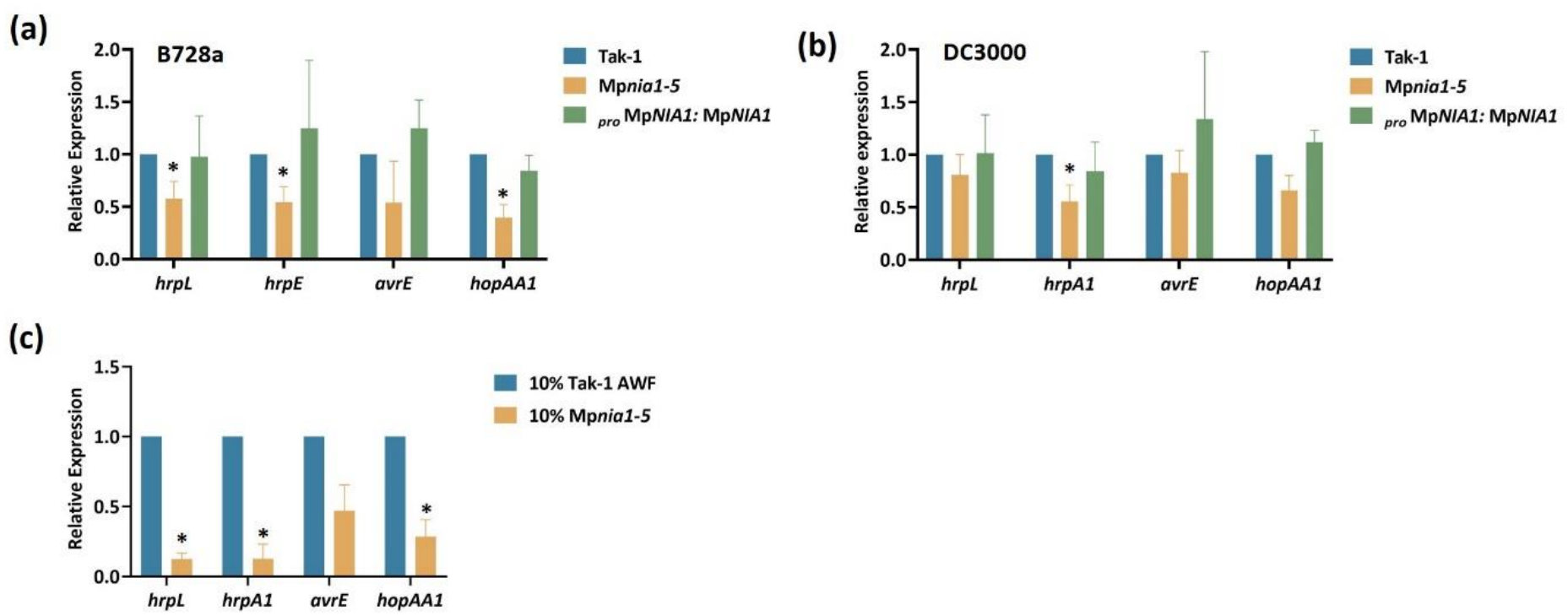
*Pseudomonas* T3SS gene expression is reduced in Mp*nia1* and by Mp*nia1* AWF. (a) RT-qPCR analysis of the T3SS-associated genes *hrpL*, *hrpE*, *avrE*, and *hopAA1* in *Pseudomonas syringae* pv. *syringae* B728a isolated from Tak-1, Mp*nia1-5*, and the Mp*NIA1* complemented line at 6 h after inoculation. Expression levels are shown relative to bacteria isolated from Tak-1, which was set to 1. Data are presented as means ± SD from three independent biological replicates. Statistical significance was determined separately for each gene by one-way ANOVA on ΔCt values followed by Tukey’s HSD test. *P < 0.05. (b) RT-qPCR analysis of *hrpL*, *hrpA1*, *avrE*, and *hopAA1* expression in *P. syringae* pv. *tomato* DC3000 isolated from the same plant genotypes at 6 h after inoculation. Expression levels, replication, and statistical analysis are as described in (a). (c) RT-qPCR analysis of *hrpL*, *hrpA1*, *avrE*, and *hopAA1* expression in DC3000 at 6 h after inoculation into *hrp*-inducing medium containing 10% (v/v) apoplastic washing fluid (AWF) from Tak-1 or Mp*nia1-5*. Expression levels are shown relative to the Tak-1 AWF treatment, which was set to 1. Data are presented as means ± SD from three independent experiments. Statistical significance was determined separately for each gene using a one-sample t-test. *P < 0.05.

To determine whether the altered apoplastic environment itself could influence T3SS activation while minimizing the influence of other *in planta* factors, bacteria were cultured in *hrp*-inducing medium supplemented with 10% AWF from Tak-1 or Mp*nia1*. Adding Mp*nia1* AWF strongly reduced T3SS-associated gene expression, with *hrpL* expression falling to approximately 20% of the level observed with Tak-1 AWF, indicating that the altered Mp*nia1* apoplastic environment can directly suppress *Pseudomonas* T3SS gene expression (Fig. 6c).

## Discussion

Our study establishes MpNIA1 as the predominant functional nitrate reductase in *Marchantia polymorpha*, with an essential role in normal growth and development. Despite the physiological defects, loss of Mp*NIA1* increased resistance to virulent *Pseudomonas* without evidence of broadly enhanced immune responses. This unexpected phenotype suggests that nitrate reductase contributes to plant–pathogen interactions beyond its established role in NO-mediated defence, raising the possibility that broader physiological changes resulting from NR loss also influence disease outcome (Modolo *et al*., 2005; Oliveira *et al*., 2010).

Protein BLAST and phylogenetic analyses identified two putative nitrate reductase homologues in *Marchantia*. The presence of multiple NR isoforms is not unusual in plants. *Arabidopsis* and rice also contain multiple NR genes that make unequal but measurable contributions to total NR activity (Mohn *et al*., 2019; Teng *et al*., 2025). In *Marchantia*, however, MpNIA1 and MpNIA2 showed a much more pronounced functional distinction. Loss of Mp*NIA1* abolished detectable NR activity and nitrate dependent growth, whereas Mp*nia2* retained wild type NR activity and showed no detectable phenotype under the conditions examined. This difference is reasonable considering the protein architecture of MpNIA2, which, although phylogenetically related to plant NRs, lacks the heme binding and FAD/NAD(P)H reductase domains required for conventional electron transfer during nitrate reduction. The absence of any additional phenotype in the Mp*nia1* Mp*nia2* double mutant, together with the low transcript abundance of Mp*NIA2*, further suggests Mp*NIA2* does not encode a conventional functional nitrate reductase, although whether it retains a specialised function remains unknown.

The role of NR in plant physiology has long been recognised, with genetic studies showing that loss of NR function causes broad physiological and developmental disruptions beyond simply affecting nitrate utilisation. In *Arabidopsis*, the *nia1 nia2* double mutant shows stunted growth, reduced chlorophyll accumulation, altered root development and early flowering (Wang *et al*., 2004; Lombardo *et al*., 2006; Seligman *et al*., 2008; Pan *et al*., 2019). Mp*nia1* mutants showed a largely comparable phenotype, including strongly reduced vegetative growth and chlorophyll content, together with altered rhizoid development and earlier formation of reproductive structures. Moreover, Mp*NIA1* also affected gemma cup production, a developmental feature specific to the *Marchantia* life cycle. Such species-specific effects of NR disruption are not unique to *Marchantia*, with altered tillering reported in rice and impaired nodule development in legumes (Gao *et al*., 2019; Bosseno *et al*., 2026). Together, these findings indicate that the overall physiological and developmental consequences of disrupted nitrate reduction are largely conserved across land plants, while the specific phenotypic outcomes slightly differ among species.

Despite the severe physiological and developmental defects of Mp*nia1*, the mutant showed increased resistance to both virulent *Pseudomonas syringae* strains tested in this study, with lower bacterial accumulation in both interactions and strongly reduced disease symptoms and cell death during B728a infection. This is unexpected, as the *Arabidopsis nia1 nia2* mutant, a widely used genetic model for studying NO in plant immunity, shows reduced NO production before and during infection with avirulent *Pseudomonas*, fails to mount a normal hypersensitive response, and supports significantly greater bacterial accumulation (Oliveira *et al*., 2010). Although this relationship has been established more clearly in interactions with avirulent *Pseudomonas* and is less consistent during compatible interactions (Shi *et al*., 2015), the enhanced resistance of Mp*nia1* is nevertheless opposite to that expected from the conventional NR–NO defence model.

One possibility was that loss of Mp*NIA1* enhances plant immunity, and this seems to be supported by the stronger rapid ROS burst following treatment with the chitin derived oligosaccharide GN6. However, this transient increase in ROS production was not accompanied by higher PTI responsive gene expression or greater H₂O₂ accumulation during infection. Previous studies in *Arabidopsis* have shown that loss of *NIA1* and *NIA2* disrupts ROS homeostasis, leading to increased ROS accumulation and impaired ROS scavenging (Pan *et al*., 2019). Moreover, the *nia1 nia2 noa1-2* triple mutant displays an earlier and higher ROS burst after flg22 treatment, similar to the phenotype observed in Mp*nia1* (Zhang *et al*., 2023). Together, these studies suggest that the ROS homeostasis is generally disrupted in NR deficient backgrounds, and therefore an enhanced transient ROS burst does not necessarily indicate a stronger immune response. Moreover, the transcriptome analysis further argued against this hypothesis by revealing a less extensive infection induced response in Mp*nia1* and generally lower expression of immunity related genes.

An alternative explanation for Mp*nia1* resistance was hinted by its remarkedly altered physiological state. Phenotypically, this is shown as reduced chlorophyll content, severe growth defects and eventual cessation of growth, while transcriptionally it was reflected in clear differences between Tak-1 and Mp*nia1* under mock conditions. These observations raised the possibility that Mp*nia1* resistance may not result from stronger active defence, but instead from a physiologically altered host environment that is intrinsically less permissive to bacterial growth.

The GO enrichment analysis suggested several physiological changes in Mp*nia1*, including altered pH regulation and phenolic metabolism. Direct measurements subsequently showed that the Mp*nia1* apoplast was markedly more acidic and contained higher total phenolic content. At first glance, the decrease in apoplastic pH from approximately 6.3 to 4.4 is striking, but altered proton homeostasis caused by disruption of nitrate reduction is not without prior evidence. Espen *et al*. (2004) reported that inhibition of NR lowered cytosolic pH in maize and attributed this acidification to continued proton uptake associated with nitrate acquisition that was no longer balanced by downstream nitrate reduction. Although they did not directly measure external pH, the increased plasma membrane H^+^-ATPase activity indicated that excess protons were being pumped into the apoplast, potentially causing strong apoplastic acidification.

The *in vitro* bacterial growth assays in apoplastic wash fluid directly showed that the altered apoplastic environment of Mp*nia1* restricts *Pseudomonas* growth. Among the changed properties of Mp*nia1* AWF, the lower pH was particularly interesting because it is well-established that *Pseudomonas syringae* growth and survival are strongly influenced by environmental pH. *Pst* DC3000 showed significantly reduced growth in KB medium at pH 5.5 compared with pH 6.5 and 7.8 (Yang *et al*., 2024). Under more acidic conditions, two of the three tested *P. syringae* strains did not survive two weeks of incubation in citrate buffer at pH 5.0, while none of the strains survived when the pH was reduced to 4.2 or below (Endert-Kirkpatrick & Ritchie, 1988). Given that Mp*nia1* AWF had a pH of approximately 4.4, the failure of both *Pseudomonas* strains to proliferate is consistent with the known sensitivity of *P. syringae* to acidic conditions. This was further supported by the pH adjustment experiment, in which acidifying Tak-1 AWF to the Mp*nia1* pH completely abolished bacterial growth.

At the same time, the strong inhibitory effect of Mp*nia1* AWF also raises the question of why *Pseudomonas* can still proliferate in the mutant during infection. One possible explanation is that apoplastic pH is dynamic during infection and can be modified by both the host and the pathogen. In common bean, virulent *P. syringae* pv. *phaseolicola* increased apoplastic pH from approximately 4.2 to 5.9, and preventing this alkalinization reduced bacterial colonisation and lesion formation (Geilfus *et al*., 2020). Whether a similar alkalinization occurs during infection of Mp*nia1* remains unknown, but these studies show that a strongly acidic initial apoplastic environment does not necessarily remain fixed during disease progression. The low basal pH of Mp*nia1* could therefore restrict early bacterial establishment even if the apoplastic environment subsequently becomes more favourable for growth.

Despite the clear contribution of low pH to bacterial growth restriction, acidity alone could not fully explain the inhibitory effect of Mp*nia1* AWF, as adjusting its pH to the Tak-1 level did not restore bacterial growth. The higher total phenolic content of Mp*nia1* AWF provides one possible additional factor, as plant phenolic compounds can have antibacterial activity (Dixon *et al*., 2002). Until now, several phenolic compounds isolated from *Marchantia*, including marchantin A and isoriccardin C, have been reported to possess antibacterial activity (Kámory *et al*., 1995; Son *et al*., 2020), however, the Folin–Ciocalteu assay used in this study could not identify the individual compounds responsible for the increased total phenolic content or their concentrations. It is therefore difficult to determine whether, and to what extent, phenolics contribute to the inhibitory effect of Mp*nia1* AWF. Nevertheless, a link between phenylpropanoid metabolism and bacterial resistance is well established. In *Arabidopsis*, the *pal1 pal2 pal3 pal4* quadruple mutant, in which phenylpropanoid metabolism is strongly impaired, develops more severe disease and supports greater growth of *Pst* DC3000 (Huang *et al*., 2010). Thus, although the increased bulk phenolic content of Mp*nia1* cannot identify the antibacterial factor involved, altered phenolic composition remains a plausible contributor to the growth restrictive environment of the mutant apoplast. Moreover, other unmeasured changes in the Mp*nia1* apoplast, such as nutrient availability or redox conditions, may also contribute, and the restrictive effect is likely determined by multiple environmental factors rather than a single component.

T3SS is a multiprotein secretion apparatus used by *Pseudomonas* to deliver effectors and is a major determinant of bacterial virulence (Alfano & Collmer, 2004). T3SS expression is not constitutive but responds strongly to environmental conditions encountered by *Pseudomonas* during infection (O’Malley & Anderson, 2021). In our study, T3SS associated gene expression was reduced in bacteria isolated from Mp*nia1*. More importantly, supplementation of *hrp*-inducing medium with 10% Mp*nia1* AWF caused a substantially stronger reduction than Tak-1 AWF, indicating that the soluble properties of the mutant apoplast can further suppress T3SS activation. Of the changes identified in Mp*nia1* AWF, the low pH is again a potential contributor. However, few studies have examined T3SS regulation below pH 5.5, partly because increasingly acidic conditions do not support normal growth of *Pseudomonas*. Nevertheless, a 1999 study showed that when the medium was adjusted to pH 5.0, secretion of the effector protein HrmA became undetectable compared with pH 5.5–6.0, indicating that stronger acidity can reduce T3SS output (van Dijk *et al*., 1999).

Specific host metabolites can function as cues that promote activation of the *Pseudomonas* T3SS. Anderson *et al*. (2014) showed that supplementation with metabolites including aspartate and citrate could restore mutant’s T3SS effector delivery. In our study, these metabolites were not quantified in Mp*nia1* AWF. However, loss of NR function is known to cause extensive changes in primary metabolism. In the *Arabidopsis nia1 nia2* mutant, leaf aspartate levels were reduced to approximately 60% of wild type (Modolo *et al*., 2006), while another study also reported significantly reduced citrate levels (Anderson *et al*., 2014). Although these metabolites were not measured in Mp*nia1* AWF, the strong physiological changes caused by loss of MpNIA1 are likely to alter apoplastic metabolite composition, and some of these changes could contribute to the reduced T3SS activation observed in the mutant.

Collectively, our findings uncover an unexpected connection between nitrate assimilation, apoplastic physiology and bacterial disease resistance, demonstrating that alterations in the host extracellular environment can restrict pathogen proliferation and virulence-associated gene expression without enhanced immune responses. This work expands our understanding of how nitrogen metabolism shapes plant–pathogen interactions and highlights apoplastic chemistry as an underexplored determinant of disease susceptibility, opening new possibilities for improving plant resistance through manipulation of the extracellular environment.

## Supporting information

Methods S1 Supplementary experimental methods

Table S1 Primer sequences used in this study

Table S2 Differentially expressed genes (DEGs) identified from RNA-seq comparisons

## Acknowledgments

We would like to acknowledge Dr Philip Carella (John Innes Centre, UK) for kindly providing the B728a-lux and B728a Δ*hrcC* strains and for generously sharing his expertise and demonstrating experimental techniques. We would also like to thank Dr Lucas Frungillo for his valuable feedback and constructive suggestions.

## Author contributions

JZ designed and conducted the experiments, analysed the data and wrote the manuscript. YL conceived the original research project, provided intellectual input throughout the study and revised the manuscript. GL supervised the early stages of the research. JG provided scientific direction and supervision during the later stages of the research, contributed to the interpretation of results and revised the manuscript.

## Notes

### Competing Interest Statement

The authors have declared no competing interest.

