## Supplementary material for "Nitrate reductase shapes the apoplastic environment and bacterial susceptibility in *Marchantia polymorpha*": Methods S1 Supplementary experimental methods

**Public expression data analysis**

Expression data for Mp*NIA1* and Mp*NIA2* across different *Marchantia polymorpha* tissues, developmental stages and stress conditions were downloaded from the MarpolBase Expression platform (Kawamura *et al.*, 2022). The expression profiles were presented as heatmaps generated in R.

**Chlorophyll extraction and quantification**

Two 5-mm-diameter thallus discs were collected from each plant and put in a single tube, then frozen and homogenised to a fine powder. Ice cold 80% (v/v) acetone (1 ml) was added to each tube, and the extracts were centrifuged at 13,300 rpm for 10 min at 4°C. Absorbance of the supernatant was measured at 664 and 647 nm, and chlorophyll a and b concentrations were calculated according to Porra *et al.* (1989).

**Histology analysis**

Histology analysis was performed on 21-day-old plants as described in (Lu *et al.*, 2024). Transverse sections (8 μm) were stained with 0.05% (w/v) Ruthenium Red for 1 min, followed by 0.04% (w/v) Toluidine Blue for 1 min. Sections were visualised using a Nikon Eclipse E600 microscope with a 40× objective.

**Bacterial load quantification by luminescence**

To quantify bacterial load by luminescence, the autoluminescent B728a-lux strain was infiltrated into plants using the same method described in the main Materials and Methods. Thallus discs were collected at the indicated time points and floated in 100 μl water in a 96-well plate. Luminescence was measured using a Tecan Infinite M200 Pro plate reader.

**Plant crude extract**

Whole plants were ground in sterile water at a ratio of 1 ml per 0.5 g fresh weight to obtain a uniform slurry. The homogenate was centrifuged at 10,000 × *g* for 10 min at 4°C, and the supernatant was collected as the crude plant extract. Extracts were kept on ice and used immediately. The pH and total phenolic content were measured using the same methods described for AWF.

**Kawamura S, Romani F, Yagura M, Mochizuki T, Sakamoto M, Yamaoka S, Nishihama R, Nakamura Y, Yamato KT, Bowman JL, et al. 2022.** MarpolBase Expression: A Web-Based, Comprehensive Platform for Visualization and Analysis of Transcriptomes in the Liverwort Marchantia polymorpha. *Plant and Cell Physiology* **63**(11): 1745-1755.

**Lu Y-T, Loue-Manifel J, Bollier N, Gadient P, De Winter F, Carella P, Hoguin A, Grey--Switzman S, Marnas H, Simon F, et al. 2024.** Convergent evolution of water-conducting cells in Marchantia recruited the ZHOUPI gene promoting cell wall reinforcement and programmed cell death. *Current Biology* **34**(4): 793-807.e797.

**Porra RJ, Thompson WA, Kriedemann PE. 1989.** Determination of accurate extinction coefficients and simultaneous equations for assaying chlorophylls a and b extracted with four different solvents: verification of the concentration of chlorophyll standards by atomic absorption spectroscopy. *Biochimica et Biophysica Acta (BBA)-Bioenergetics* **975**(3): 384-394.
