## Supplementary figures (Fig. S1-S8) for "Nitrate reductase shapes the apoplastic environment and bacterial susceptibility in *Marchantia polymorpha*"

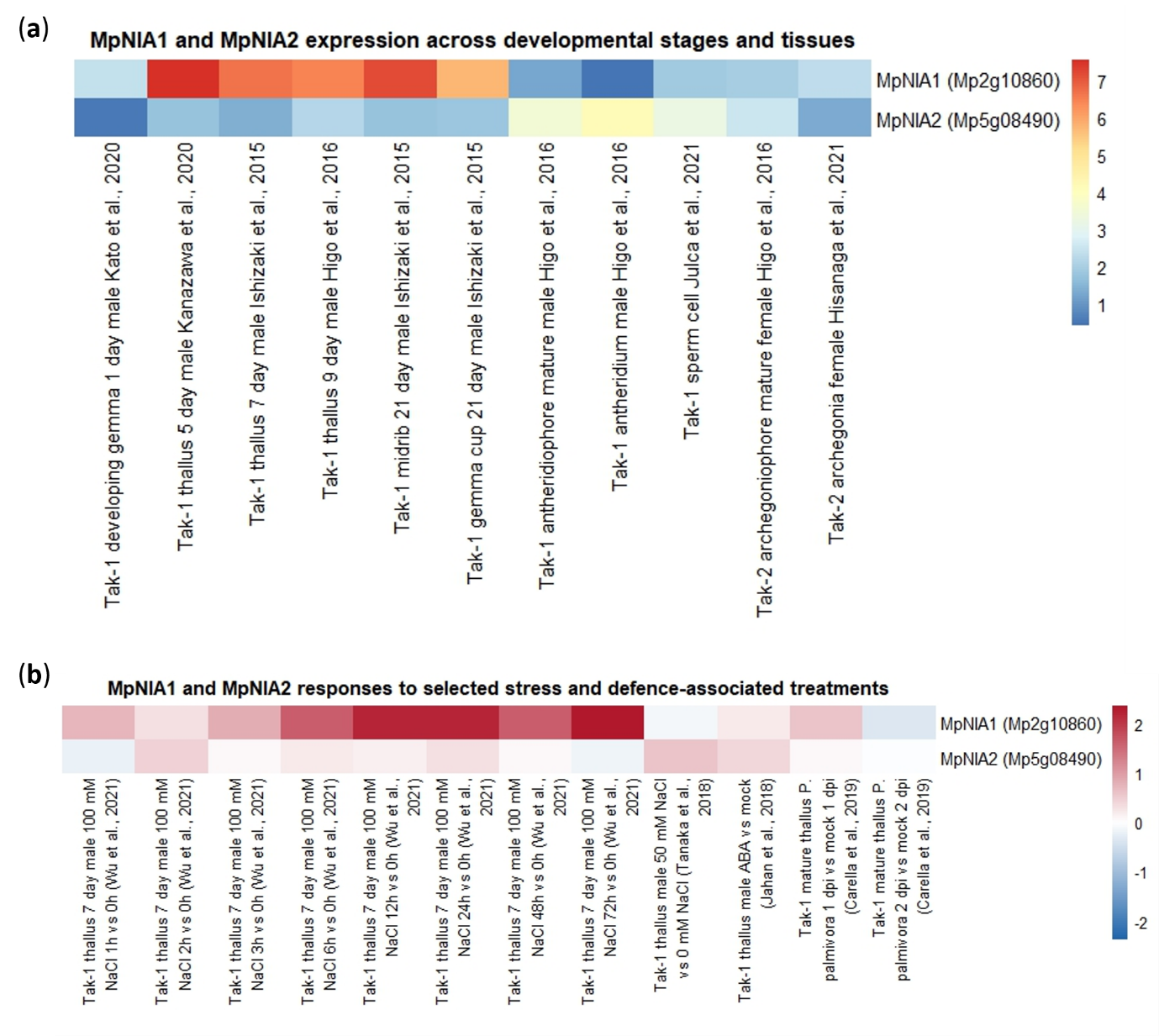

**Fig. S1 Expression profiles of Mp*NIA1* and Mp*NIA2* during plant development and stress responses.**

(a) Heatmap showing the expression profiles of Mp*NIA1* and Mp*NIA2* across different *M. polymorpha* tissues and developmental stages. The colour scale indicates gene expression levels presented as log₂(mean TPM + 1). (b) Heatmap showing the expression responses of Mp*NIA1* and Mp*NIA2* to different stresses, including NaCl, abscisic acid (ABA), and *Phytophthora palmivora* treatments. The colour scale indicates log₂ responses relative to the corresponding matched controls. Data were obtained from publicly available transcriptomic datasets available through the MarpolBase Expression platform, with the source study indicated for each condition.

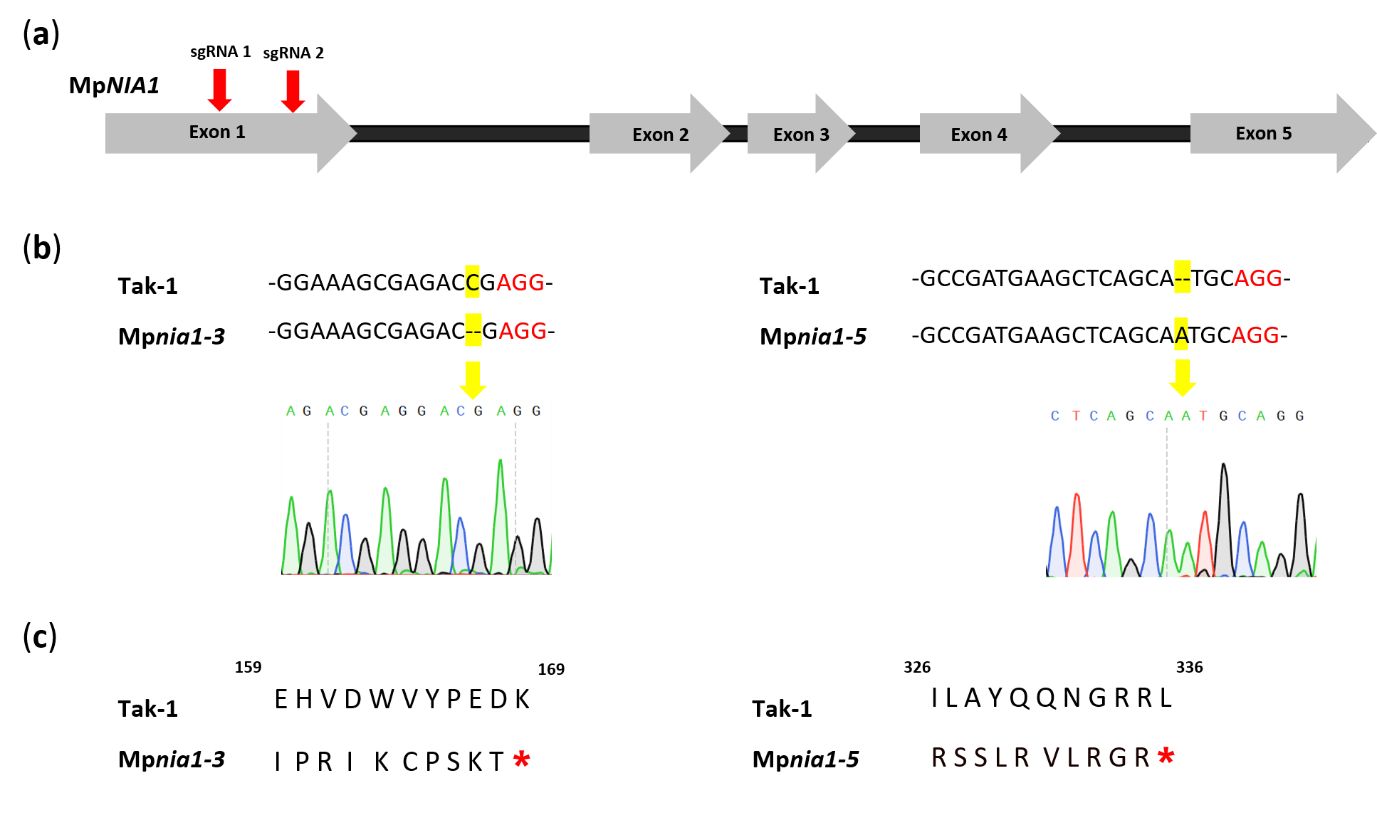

**Fig. S2 Generation and validation of CRISPR/Cas9-edited Mp*nia1* alleles.**

(a) Schematic representation of the Mp*NIA1* gene showing exon structure and the two sgRNA target sites, indicated by red arrows. (b) Sequence validation of Mp*nia1-3* and Mp*nia1-5*. The PAM (AGG) is shown in red, with sequence changes highlighted in yellow. Corresponding Sanger sequencing chromatograms are shown with the edited positions indicated. (c) Predicted protein sequences of Mp*nia1-3* and Mp*nia1-5*. Asterisks (*) indicate premature stop codons.

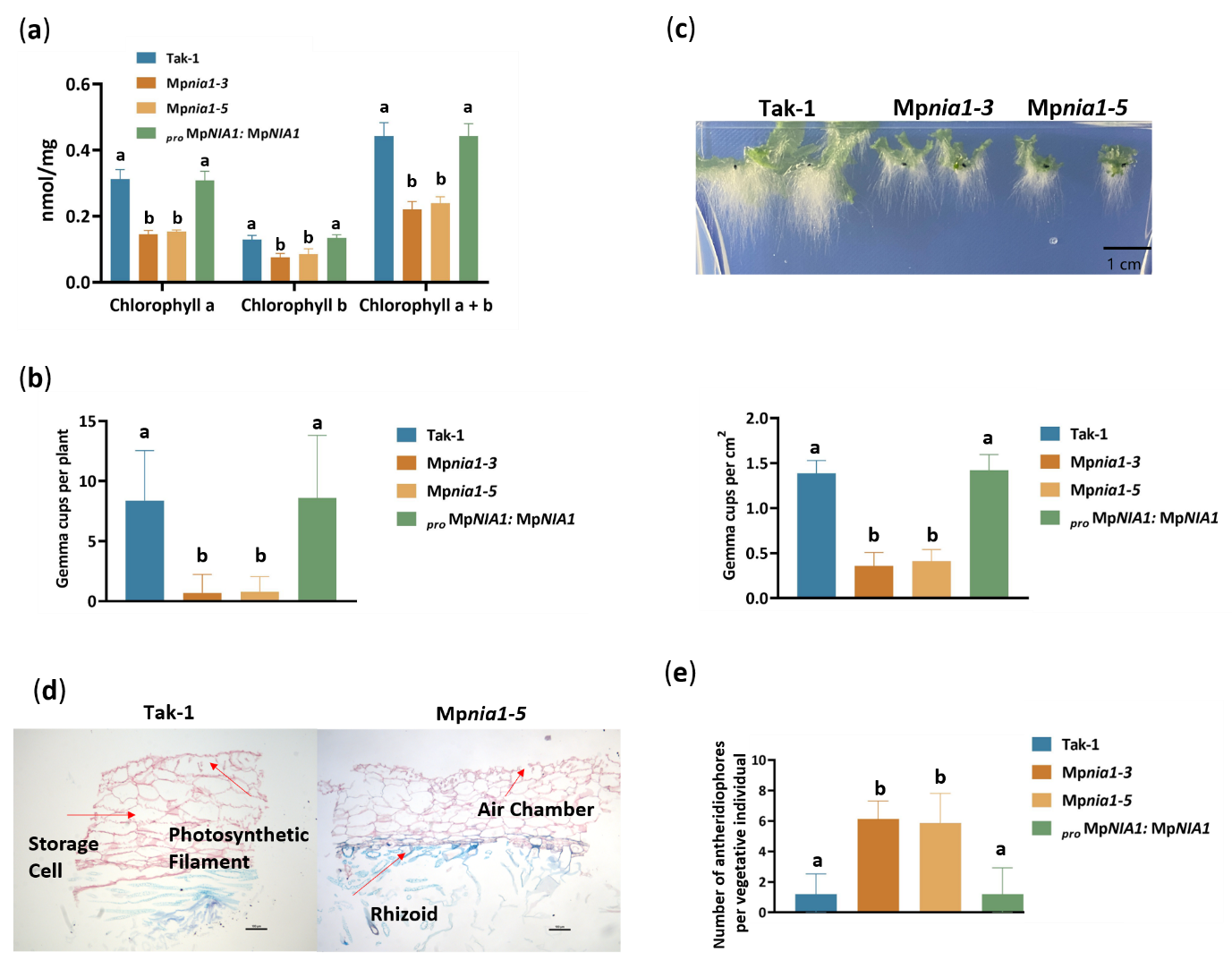

**Fig. S3 Additional phenotypic characterization of Mp*nia1* mutants.**

(a) Chlorophyll a, chlorophyll b, and total chlorophyll (a + b) content in 28-day-old Tak-1, Mp*nia1-3*, Mp*nia1-5*, and the Mp*NIA1* complemented line grown on Johnson’s medium. Chlorophyll content is expressed as nmol mg⁻¹ fresh weight. Data are presented as means ± SD from three independent experiments, each comprising four biological replicates per genotype. (b) Gemma cup number per plant and gemma cup number normalised to thallus area in 21-day-old Tak-1, Mp*nia1-3*, Mp*nia1-5*, and the Mp*NIA1* complemented line. Data are presented as means ± SD from three independent experiments, each comprising 10 biological replicates per genotype. (c) 21-day-old Tak-1, Mp*nia1-3*, and Mp*nia1-5* gemmalings grown on Johnson’s medium with plates oriented upright. Scale bar = 1 cm. (d) Transverse sections of 21-day-old Tak-1 and Mp*nia1-5* thallus stained with Ruthenium Red and Toluidine Blue. Major structures are indicated by arrows. Scale bar = 100 µm. (e) Number of antheridiophores per vegetative individual in 28-day-old Tak-1, Mp*nia1-3*, Mp*nia1-5*, and the Mp*NIA1* complemented line grown on sterilised soil in plastic containers under supplementary far-red light. Data are presented as means ± SD from three independent experiments, each comprising eight biological replicates per genotype. Statistical significance in (a), (c) and (e) was determined by one-way ANOVA followed by Tukey’s HSD test. Groups not sharing a letter are significantly different (P < 0.05).

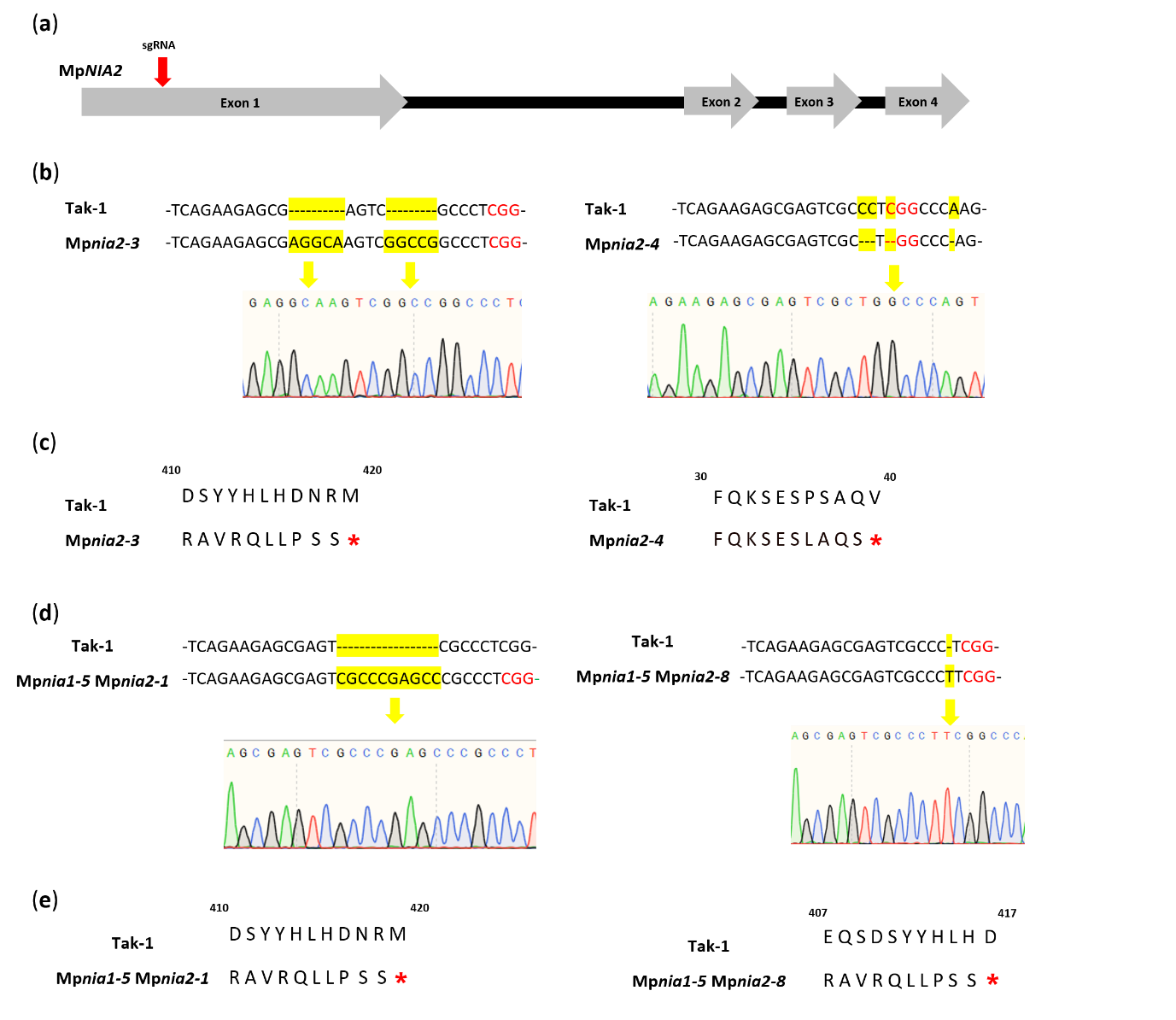

**Fig. S4 Generation and validation of CRISPR/Cas9-edited Mp*nia2* and Mp*nia1* Mp*nia2* alleles.**

(a) Schematic representation of the Mp*NIA2* gene showing exon structure and the two sgRNA target sites, indicated by red arrows. (b) Sequence validation of Mp*nia2-3* and Mp*nia2-4*. The PAM (AGG) is shown in red, with sequence changes highlighted in yellow. Corresponding Sanger sequencing chromatograms are shown with the edited positions indicated. (c) Predicted protein sequences of Mp*nia2-3* and Mp*nia2-4*. Asterisks (*) indicate premature stop codons. (d) Sequence validation of Mp*nia1-5* Mp*nia2-1* and Mp*nia1-5* Mp*nia2-8*, generated by CRISPR/Cas9 targeting of Mp*NIA2* in the Mp*nia1-5* background. The PAM (AGG) is shown in red, with sequence changes highlighted in yellow. Corresponding Sanger sequencing chromatograms are shown with the edited positions indicated. (e) Predicted Mp*NIA2* protein sequences of Mp*nia1-5* Mp*nia2-1* and Mp*nia1-5* Mp*nia2-8*. Asterisks (*) indicate premature stop codons.

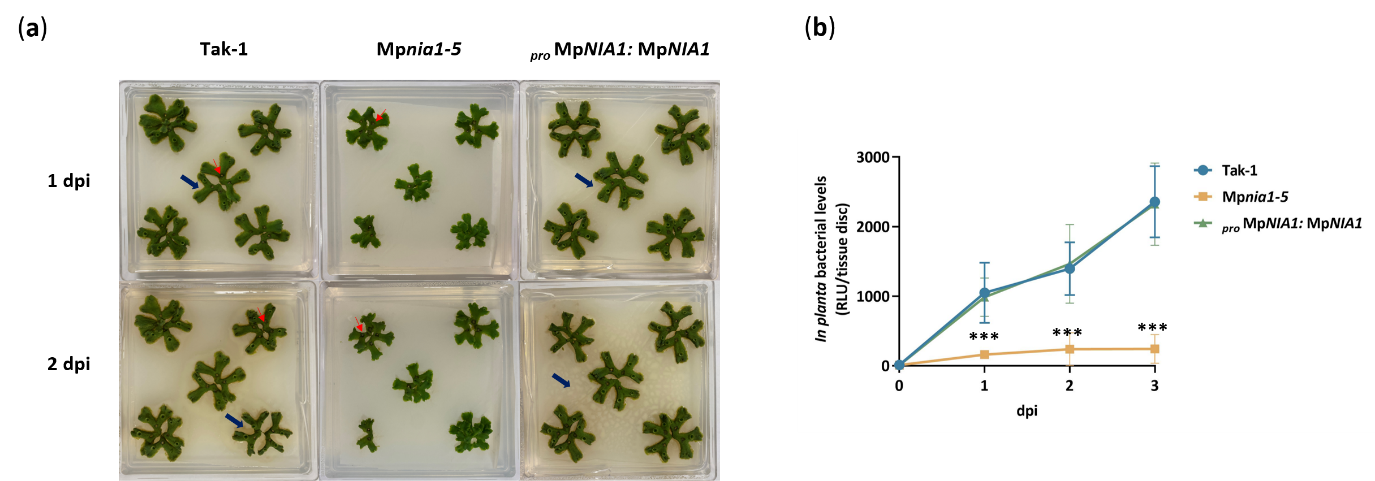

**Fig. S5. Loss of Mp*NIA1* restricts B728a accumulation and disease progression.**

(a) Representative disease symptoms of Tak-1, Mp*nia1-5*, and the Mp*NIA1* complemented line at 1 and 2 dpi after toothpick inoculation with *Pseudomonas syringae* pv. *syringae* B728a. Red arrowheads indicate the inoculation sites. Dark blue arrows indicate yellowing of the agar surrounding Tak-1 and the complemented line due to *P. syringae* growth, which was visible from 1 dpi and became more pronounced by 2 dpi. (b) Luminescence quantification of *Pseudomonas syringae* pv. *syringae* B728a in Tak-1, Mp*nia1-5*, and the Mp*NIA1* complemented line from tissue discs at 0–3 dpi. Luminescence is expressed as relative light units (RLU). Data are presented as means ± SEM from three independent experiments, each comprising 10 biological replicates per genotype. Statistical significance was determined separately at each time point by one-way ANOVA followed by Tukey’s HSD test. ***P < 0.001.

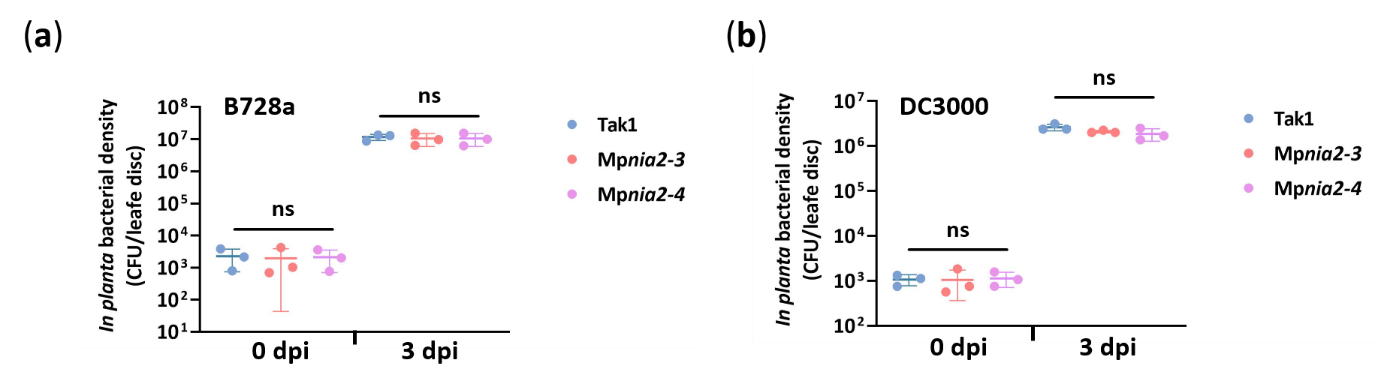

**Fig. S6. Loss of Mp*NIA2* does not affect susceptibility to B728a or DC3000.**

(a) In planta bacterial growth of *Pseudomonas syringae* pv. *syringae* B728a in Tak-1, Mp*nia2-3*, and Mp*nia2-4* at 0 and 3 dpi after vacuum infiltration, quantified by colony-forming unit (CFU) counting from tissue discs. Data are presented as means ± SD from three independent experiments, with each point representing the mean of six biological replicates. Statistical significance was determined separately at each time point by one-way ANOVA followed by Tukey’s HSD test. ns, not significant. (b) In planta bacterial growth of *P. syringae* pv. *tomato* DC3000 in the same genotypes at 0 and 3 dpi after vacuum infiltration, quantified as described in (a). Data presentation and statistical analysis are as described in (a).

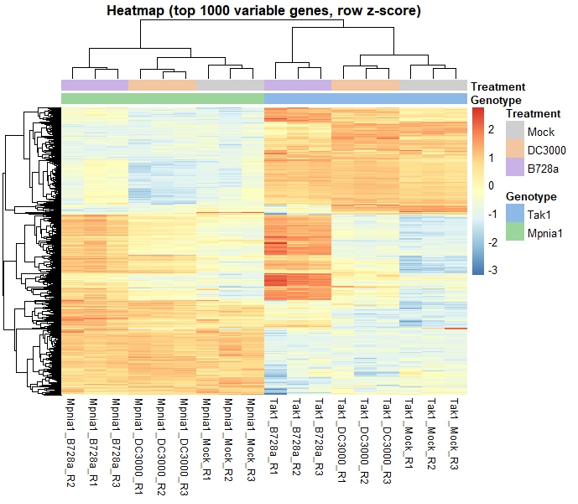

**Fig. S7. Transcriptomic profiles of Tak-1 and Mp*nia1-5* under mock treatment and *Pseudomonas* infection.**

Heatmap showing the 1,000 most variable genes across Tak-1 and Mp*nia1-5* following mock, DC3000, or B728a treatment. Expression values were scaled by row (Z-score). Columns represent individual biological replicates, with three replicates per genotype and treatment. Genes and samples were grouped by hierarchical clustering, with annotation bars indicate genotype and treatment. The colour scale represents relative expression for each gene across samples.

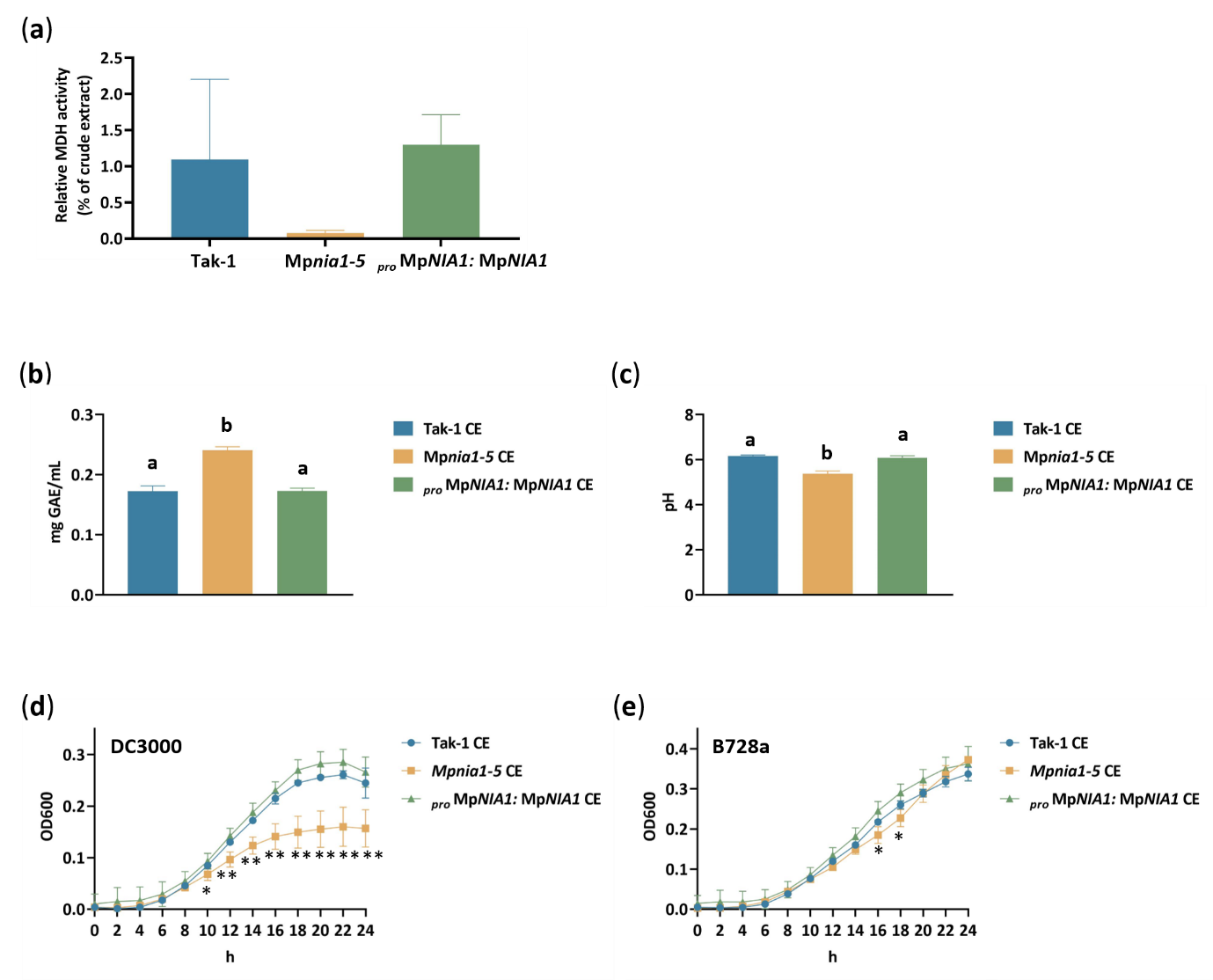
**Fig. S8. Mp*nia1* crude extracts show altered physicochemical properties and restrict *Pseudomonas* growth.**

(a) Relative malate dehydrogenase (MDH) activity in apoplastic washing fluid (AWF) from Tak-1, Mp*nia1-5*, and the Mp*NIA1* complemented line, shown as a percentage of the activity measured in the corresponding total crude leaf extract. Data are presented as means ± SD from three independent AWF preparations, each obtained from a separate batch of plants. (b) Total phenolic content in crude extract (CE) from Tak-1, Mp*nia1-5*, and the Mp*NIA1* complemented line, quantified using the Folin–Ciocalteu assay and expressed as mg gallic acid equivalents per mL (mg GAE mL⁻¹). Data are presented as means ± SD from three independent experiments, each comprising four biological replicates per genotype. Statistical significance was determined by one-way ANOVA followed by Tukey’s HSD test. Groups not sharing a letter are significantly different (P < 0.05). (c) pH of crude extract (CE) from Tak-1, *Mpnia1-5*, and the Mp*NIA1* complemented line. Data are presented as means ± SD from three independent CE preparations, each obtained from a separate batch of plants. Statistical significance was determined by one-way ANOVA followed by Tukey’s HSD test. Groups not sharing a letter are significantly different (P < 0.05). (d, e) Growth of *Pseudomonas syringae* pv. *tomato* DC3000 (d) and *P. syringae* pv. *syringae* B728a (e) in crude extract from Tak-1, Mp*nia1-5*, and the Mp*NIA1* complemented line. Bacterial growth was monitored by OD_600_ over 24 h. Data are presented as means ± SD from three independent biological CE preparations, each measured with four technical replicate wells. Statistical significance was determined separately at each time point by one-way ANOVA followed by Tukey’s HSD test. *P < 0.05, **P < 0.01.
